# Evolutionary history is tightly correlated with phenotypic, ecological, and behavioral traits in *Vireo* and *Pachysylvia* (Aves: Vireonidae)

**DOI:** 10.64898/2026.12.23.776448

**Authors:** Linnea N. M. Schaefer, Carla Cicero, Phred M. Benham, Lauryn Benedict, Rauri C. K. Bowie

## Abstract

Trait differentiation serves a fundamental role in lineage diversification, and joint assessment of multi-trait and genetic datasets provides insight into patterns of speciation, especially within cryptically diverse clades. One such clade is the vireos (*Vireo*) and canopy greenlets (*Pachysylvia*), a group of songbirds that occupy a wide range of temperate and tropical ecosystems, show conserved plumage and morphological traits, and have diverged behaviorally. Here, we aggregate and analyze a species-level trait dataset using a new multilocus phylogeny to explore phenotypic, ecological, and behavioral trait evolution and to test whether specific traits are phylogenetically conserved or labile. In agreement with prior data, we found *Vireo* split into eye-ringed, spectacled, and eye-lined groups. We also found *Pachysylvia* nested within *Vireo* and uncovered several polyphyletic vireo species. Using this phylogenetic framework, we found that plumage, bill morphology, body size, habitat preference, foraging ecology, and song characteristics were phylogenetically conserved. Migratory behavior was the most labile trait. We also found associations between song and morphology, latitude of the breeding range, and island endemism. While phylogenetic divergence in *Vireo* and *Pachysylvia* was accompanied by changes in species-specific traits, lineage diversification was constrained such that evolutionary history predicts an array of phenotypic, ecological, and behavioral traits.

**RESUMEN:** La diferenciación de rasgos desempeña un papel fundamental en la diversificación de linajes, y la evaluación conjunta de múltiples rasgos y datos genéticos aporta información sobre los patrones de especiación, especialmente en clados con diversidad críptica. Uno de estos clados es el de los vireos (*Vireo*) y los verdillos de dosel (*Pachysylvia*), un grupo de aves canoras que ocupan un rango amplio de ecosistemas templados y tropicales, muestran rasgos de plumaje y morfológicos conservados, y han divergido conductualmente. En este trabajo, recopilamos y analizamos datos a nivel de especie utilizando una filogenia multilocus nueva para explorar la evolución de rasgos fenotípicos, ecológica, y conductuales, y para probar si rasgos específicos son filogenéticamente conservados o lábiles. En concordancia con datos previos, encontramos que *Vireo* se divide en grupos de anillo ocular, anteojos y línea ocular. También encontramos que *Pachysylvia* se anida dentro de *Vireo*, y detectamos varias especies polifiléticas de *Vireo*. Utilizando este marco filogenético, encontramos que el plumaje, la morfología del pico, el tamaño corporal, la preferencia de hábitat, la ecología de forrajeo y las características del canto estaban filogenéticamente conservados. El comportamiento migratorio fue el rasgo más lábil. También encontramos asociaciones entre el canto y la morfología, la latitud del área de reproducción y el endemismo insular. Si bien la divergencia filogenética en *Vireo* y *Pachysylvia* estuvo acompañada de cambios en rasgos específicos de cada especie, la diversificación de los linajes estuvo restringida, de modo que la historia evolutiva predice un conjunto de rasgos morfológicos y conductuales.

## INTRODUCTION

The role of trait evolution in lineage diversification is a fundamental question in evolutionary biology. In the past decade, the availability of species-specific trait data has expanded rapidly due to concerted efforts to capture, curate, and publish such information (e.g., Guralnick *et al*., 2016; Tobias *et al*., 2022). Integrating genetic information with trait data is a powerful means for studying macroevolution and for enabling accurate delimitation of species (Zamudio *et al*., 2016; Venkatraman *et al*., 2019; Cicero *et al*., 2021). Studies that examine phenotypic, ecological, and behavioral traits are key for understanding geographic variation, reproductive isolation, environmental adaptation, speciation, and other processes that shape biodiversity through space and time.

Selection and drift lead to variation in traits that may be important for local adaptation and speciation (Price, 2007). These traits include morphological characteristics, physiological capacities, color variation, acoustic signals, nesting and foraging behavior, and habitat or bioclimatic specificity (e.g., Johnson & Cicero, 2002; Toews & Irwin, 2008; Cornuault *et al*., 2015; Gwee *et al*., 2019; Cicero *et al*., 2022; Noll *et al*., 2026). Rates and patterns of trait diversification are highly variable and have been shown to be independent of clade age (Phillips *et al*., 2020), with some groups having traits that show correlated evolution while others exhibit independent trait trajectories. For example, song complexity and plumage ornamentation show an inverse relationship in cardueline finches (Fringillidae; Badyaev *et al.,* 2002) while the same traits in tanagers (Thraupidae) are uncorrelated (Mason *et al*., 2014). Furthermore, selective pressures may act antagonistically and result in functional trade-offs that affect ecological divergence or reproductive isolation. Avian bills are an example of a trait that may adapt rapidly in response to shifting resource availability and climatic conditions (e.g., Boag & Grant, 1981; Benham & Bowie, 2021; Subasinghe *et al.,* 2025), but changes in bill size and shape will also affect vocal performance with potential consequences for reproductive success or isolation (Friedman *et al*., 2019). Because trait evolution is often constrained by phylogenetic history, it is critical to examine trait variation within a phylogenetic framework.

Functional avian morphological and behavioral traits show mixed evidence of phylogenetic conservatism vs. lability. Bill shape is labile in some groups and often reflects ecological adaptation (e.g., Darwin’s finches; Mallarino *et al*., 2012) but is subject to strong phylogenetic constraints in other groups (e.g., raptors; Bright *et al*., 2016). For plumage traits that are highly variable and exhibit a range of ecological functions and evolutionary origins (Mason & Bowie, 2020), studies which have examined phylogenetic signal have yielded mixed results (e.g., Somveille *et al*., 2016; Cicero *et al*., 2020; Delhey *et al*., 2022). Likewise, some studies have shown migration in birds to be phylogenetically constrained because of its importance to avian life history (e.g., New World warblers; Mitchell *et al*., 2019) while others have demonstrated lability with multiple transitions in migratory strategy (e.g., New World flycatchers; Gómez-Bahamón *et al*., 2020). Although one might expect foraging and nesting behaviors to be relatively plastic, data from diverse avian groups including flycatchers (Johnson & Cicero, 2002), swallows (Winkler & Sheldon, 1993), and sparrows (Cicero *et al.,* 2020) have shown a close association of such traits with phylogenetic history. These examples illustrate the complexity of trait diversification patterns within birds and highlight the importance of testing trait evolution across many branches of the avian lineage.

Drivers of acoustic signaling traits in birds also has been a topic of special interest, especially among oscine passerines where learning allows for cultural evolution to work in concert with biological evolution to shape songs (Gil & Gahr, 2002; Friis *et al*., 2021; McEntee *et al*., 2021; Podos & Webster, 2022; James *et al*., 2026). Song traits can vary in response to ecological pressures, contribute to reproductive isolation, and may exhibit phylogenetic conservatism or lability. Multiple hypotheses (e.g., acoustic adaptation, morphological and/or phylogenetic constraints, sexual selection) have been proposed to explain song variation as a function of ecology, morphology, phylogeny, behavior, and geography (Rothstein & Fleischer, 1987; Singh & Price, 2015; Arato & Fitch, 2021; Demery *et al.,* 2021; Bacquelé *et al*., 2026). In passerine species that learn their songs (Rundstrom & Creanza, 2021), environmental factors have been shown to drive changes in song traits through space and time (e.g., Derryberry, 2009; Derryberry *et al*., 2018; Karin *et al*., 2018; Sanchez *et al*., 2023). Furthermore, habitat and isolation history have been invoked to explain regional differences in song between closely related pairs of species, although the magnitude of geographic song divergence varies (Phung & Toews, 2024). Ecological selection appears to be the primary driver of song evolution in some avian families (e.g., Derryberry *et al.,* 2018), whereas morphology and phylogenetic history are greater constraints in other families (Mejias *et al.,* 2020).

Here we explore trait evolution across 29 of 34 species in the genus *Vireo* (referred to as “vireos”), an ecologically and behaviorally diverse songbird lineage in the family Vireonidae (Clements *et al*., 2025). In addition, we include four of five species of “canopy” greenlets (*Pachysylvia*, formerly “canopy” *Hylophilus;* Chesser *et al*., 2016) which were recently shown to form an unresolved polytomy with *Vireo* (Slager *et al*., 2014). Five vireos and one greenlet species were excluded from this study due to lack of available genetic material. Vireos and greenlets are distributed in North, Central, and South America as well as Caribbean islands where some species have diversified into endemic forms. Vireos and greenlets are largely insectivorous and occupy a wide variety of habitats including temperate forest (deciduous, coniferous, pine-oak), subtropical and tropical forest (lowland and montane, cloud forest and rainforest), mangroves, and xeric scrubland (Winkler *et al*., 2020). Although *Vireo* species are relatively conserved in their external morphology (e.g., body and bill are generally similar in size and shape), they differ in internal morphology (jaw musculature; Orenstein & Barlow, 1981) and in plumage, foraging ecology, migratory behavior, and song characteristics (Saunders, 1951; Hamilton, 1958, 1962; Borror, 1972; Mejías *et al*., 2020). Likewise, *Pachysylvia* species are similar morphologically but can be distinguished by plumage and song; behaviorally, the species in this genus are largely sedentary and arboreal foragers. Prior studies have shown that morphologically similar taxa may harbor cryptic diversity (e.g., *V. gilvus* complex, Carpenter et al., 2022a), and that syntopic species may co-exist by occupying different vegetational strata to reduce resource competition as well as by song convergence and social mimicry (e.g., *V. olivaceus* and *V. philadelphicus*; Rice, 1978; Robinson, 1981).

Differences in plumage, habitat preference, foraging ecology, and migratory behavior have been used historically to classify vireo species into different groups (formerly recognized as subgenera *Vireo, Lanivireo*, and *Vireosylva*; American Ornithologists’ Union, 1957), to hypothesize species relationships, and to provide evidence for local adaptation and competition avoidance (Hamilton, 1958, 1962; Johnston, 1975; James, 1976). “Eye-ringed vireos” (former subgenus *Vireo*) are characterized by complete or broken rings around the eye, wing bars in most species, and thicket foraging (Hamilton, 1958, 1962). Within this group are the “spectacled vireos” (former subgenus *Lanivireo*) that are characterized by a bold, connected eye ring and arboreal foraging (Hamilton, 1958). “Eye-lined vireos” (former subgenus *Vireosylva*) have an elongate stripe over their eye, lack wing bars, and are arboreal foragers (further divided into lowland or montane by Hamilton, 1958). Co-occurrence in sympatric vireos is facilitated by habitat separation whereby species occupy either different habitats or different strata within the same habitat (Hamilton, 1958). Migratory behavior ranges from resident species to short-distance or long-distance migrants, and different populations of migratory species may either winter in the same geographic area or in different areas (synhiemic versus allohiemic migration, respectively; Hamilton, 1958, 1962).

Diagnostic song differences in vireos (Saunders, 1951; Borror, 1972) have prompted numerous researchers to examine song variation at different taxonomic levels (Bradley, 1981; Borror, 1981, 1987; Francis *et al*., 2011; Mountjoy & Ledger, 2001; Hedley, 2016; Carpenter *et al*., 2022a; Mejías *et al*., 2020; Simard-Provençal *et al*., 2025). Vireo songs have been classified into two groups based primarily on song length, although song quality and number of syllables also differ (Borror, 1972). While some species have highly variable, long and complex songs (e.g., *Vireo gilvus*), others have highly repetitive, mid-length, simple songs (e.g., *V. osburni*) or repetitive, short, one to two note songs (e.g., *V. cassinii*) (Fig. 1). Studies of song variation in vireos have found that song is influenced by isolation history (e.g., *V. griseus*, Borror, 1981; *V. gilvus*, Carpenter *et al.,* 2022b) as well as plasticity, whereby song characteristics may change within and between breeding seasons (e.g., *V. cassinii*, Hedley, 2016) or in response to anthropogenic noise (e.g., *V. plumbeus* and *V. griseus*, Francis *et al*., 2011). In addition, song repertoire size in *Vireo* appears to correlate strongly with migration distance, presumably through the influence of other life history characteristics (Mountjoy & Leger, 2001). Although *Pachysylvia* has been less well-studied with respect to song variation, songs in this genus vary from short and snappy to slightly longer with more complex motifs (Winkler *et al*., 2020). Overall, song evolution across the Vireonidae appears to be driven by phylogenetic and morphological constraints but not habitat (Mejías *et al*., 2020).

**Figure 1.**
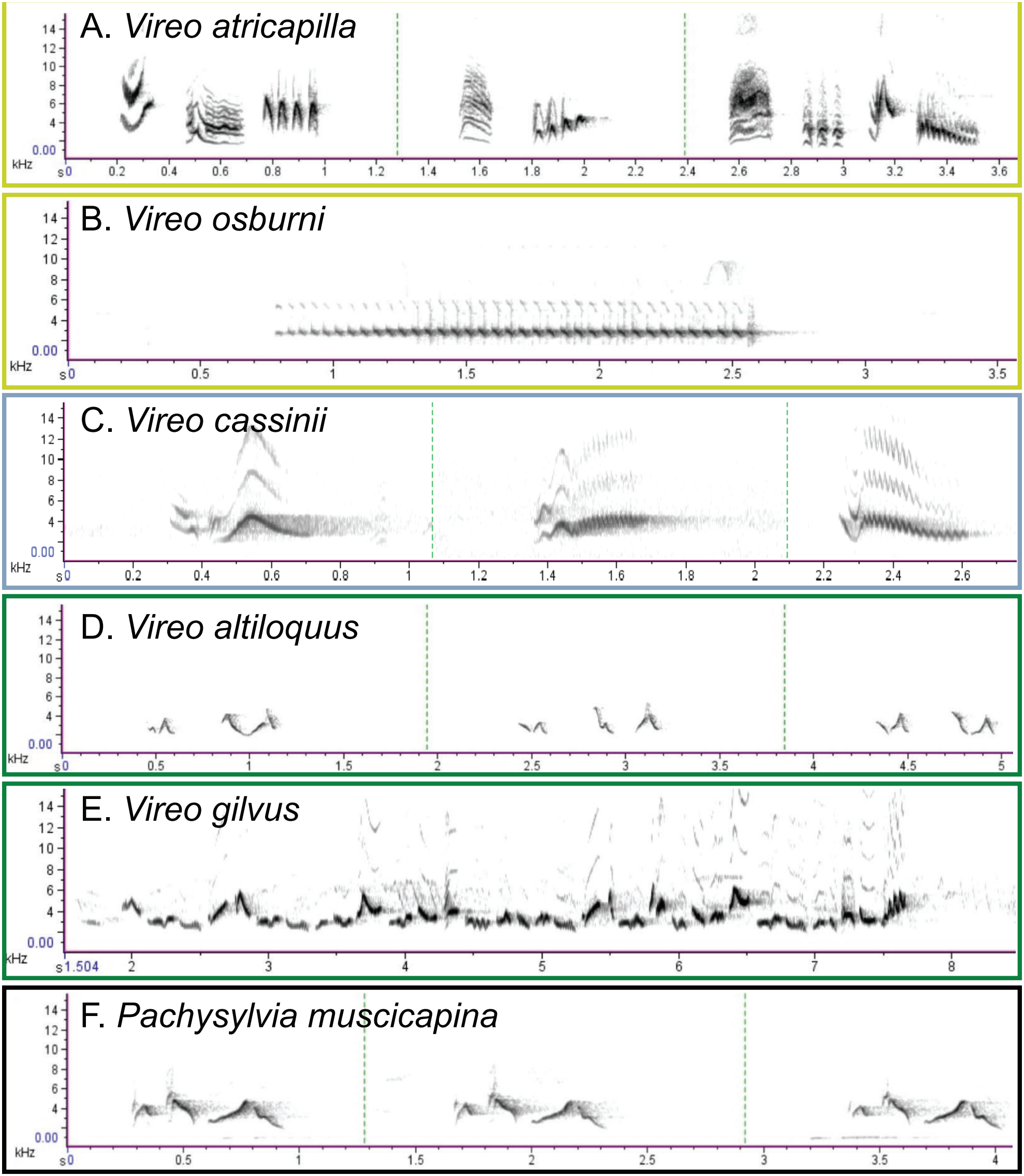
Sample spectrograms for songs of five vireos and one greenlet, with borders color-coded by clade. A, B (yellow) represent eye-ringed vireos (*Vireo atricapilla* and *V. osburni*); C (blue) is a spectacled vireo (*V. cassinii*); D, E ( green) represent eye-lined vireos (*V. altiloquus* and *V. gilvus* songs); F (black) is a greenlet (*Pachysylvia muscicapina*).

Molecular studies of interspecific and intergeneric relationships within the Vireonidae have found *Vireo* to consist of well-supported clades that separate eye-lined, eye-ringed, and spectacled groups, with *Pachysylvia* forming an unresolved polytomy within the genus (Murray *et al*., 1994; Johnson *et al.,* 1988; Cicero & Johnson, 2001; Slager *et al*., 2014). However, morphologically similar taxa may harbor substantial cryptic diversity. Within *Vireo*, variation in behavioral and ecological traits underlies cryptic species in the eye-lined and spectacled clades. For example, changes in migratory behavior (e.g., wintering individuals that remained in South America) as well as direction and timing of migration appear to have played an important role in speciation within the Red-eyed Vireo complex (*V. olivaceus*, *V. flavoviridis*, *V. altiloquus*, *V. magister*, *V. chivi*; Johnson & Zink, 1985; Battey & Klicka, 2017). In the eye-lined Eastern and Western warbling-vireo complex (*V. gilvus* and *V. swainsoni*, respectively) that was recently split (Chesser *et al*., 2025), a history of reproductive isolation has led to differences in genetics, morphology, plumage, song, molt, migration, and response to cowbird parasitism (Voelker & Rowher, 1998; Browning, 2019; Sealy *et al.,* 2000; Carpenter *et al.,* 2022a, 2022b; Simard-Provençal *et al*., 2025). Likewise, shifts in ecology, plumage pigmentation, and migratory behavior drove divergence in the spectacled Solitary Vireo clade (*V. solitarius*, *V. cassinii, V. plumbeus, V. flavifrons*; Cicero & Johnson, 1998). Thus, despite morphological conservatism, vireos harbor substantial variation in traits which have enabled diversification and sympatry within the lineage.

Joint assessment of genetic and multi-trait data is needed to advance our understanding of lineage diversification and trait evolution across this group of cryptically diverse songbirds. Here, we aggregate a species-level trait dataset for *Vireo* and *Pachysylvia*, including novel song data, and analyze traits across the lineage using a new multilocus phylogeny. We focus largely on traits that have been used to infer species relationships and lineage diversification in *Vireo* (Hamilton, 1962; Mejías *et al*. 2020). Using the new phylogeny, we test for phylogenetic signal in morphology, plumage, habitat preference, foraging ecology, migratory behavior, and song. In addition, because song form is of broad interest within the Vireonidae (Mejías *et al*. 2020), we explore the association between *Vireo-Pachysylvia* song and various putative drivers of song evolution (i.e., phylogeny, morphology, ecology, behavior, geography; Mountjoy & Leger, 2001; Podos, 2001; Collins *et al*., 2009; Weir & Wheatcroft, 2011; Weir *et al*., 2012; Singh & Price, 2015; Wei *et al.,* 2017; Demery *et al*., 2021; Leighton & Birmingham, 2021; Mikula *et al*., 2021). We also perform ancestral state reconstructions to provide insight into trait origins and patterns of diversification across the clade. Finally, we explore whether diversification of vireos across the Caribbean into island endemic forms is associated with morphological or song differences compared to mainland species (e.g., Reudink *et al.,* 2021; Robert *et al*., 2021a).

We hypothesized that plumage and foraging ecology would show phylogenetic conservatism (Hamilton, 1958, 1962; Orenstein & Barlow, 1981) whereas habitat preference and migratory behavior would show lability (Cicero & Johnson, 1998). We also predicted that certain characteristics of song (e.g., frequency, length) would be conserved (e.g., Mejias *et al*., 2020) whereas other song characteristics (e.g., complexity) might be more labile (Robert *et al.,* 2021a). Finally, we hypothesized that song variation across this clade would be most closely associated with phylogeny and morphology, mirroring findings across the entire Vireonidae (Mejias *et al*., 2020). Vireos have been widely studied because of their ecological and behavioral diversity, yet this is the first study to broadly examine the evolution of multiple traits in a phylogenetic context. In addition to enhancing our understanding of the evolutionary history of *Vireo* and *Pachysylvia*, our study provides a framework for future examination of adaptive divergence and cryptic speciation in this clade.

## METHODS

### Tissues and sequencing

We generated an independent phylogeny using four mitochondrial and three nuclear autosomal markers that differ from those used in the most recent phylogenetic study of the Vireonidae (Slager *et al*. 2014). We generated sequence data for 174 individuals with a focus on *Vireo* and *Pachysylvia* and obtained another 6 sequences from GenBank. Samples represented 50 species in all eight genera, with multiple individuals from different geographic localities for most taxa: *Cyclarhis* (n = 16)*, Erpornis* (2), *Hylophilus* (13)*, Pachysylvia* (11), *Pteruthius* (3), *Tunchiornis* (13)*, Vireo* (112), and *Vireolanius* (10). *Pteruthius* and *Erpornis* are currently treated in the family Vireonidae, although their family-level placement has been questioned (Sangster *et al*., 2022; Yuan *et al*., 2022). The *Pachysylvia* and *Vireo* samples represent 4 of 5 and 29 of 34 currently recognized species in those genera, respectively; at the time of the study, tissue samples and GenBank sequences were lacking for *V. nelsoni*, *V*. *caribaeus*, *V. masteri*, *V. sclateri*, *V. gracilirostris*, and *P. aurantiifrons*. In addition, we generated sequences for four non-vireonid outgroups from the following genera: *Oriolus* (1), *Pachycephala* (1), *Cyanocitta* (1), and *Aphelocoma* (1) for a total of 184 samples. Sample sizes are given in Table 1; details on all individuals sequenced including GenBank accession numbers are provided in Supplemental Table S1.

**Table 1.** Sample sizes for genetic and song data included in this study. All sequences were generated for this study except six that were sourced from GenBank: *Vireo atricapilla* (1), *Vireo bairdi* (1), *Vireo brevipennis* (2), *Vireolanius eximus* (1), *Vireolanius pulchellus* (1). Songs of *V. swainsoni* were not analyzed because that species was split from *V. gilvus* (Chesser *et al.,* 2025) after our dataset was completed. The full set of samples and loci sequenced is given in Supplemental Table S1.

| Taxon | Genetic Sequences | Song Recordings | Songs Analyzed |
|---|---|---|---|
| **Focal Species** |  |  |  |
| *Vireo altiloquus* (Vieillot, 1808) | 9 | 10 | 30 |
| *Vireo atricapilla* (Woodhouse, 1852) | 2 | 10 | 30 |
| *Vireo bairdi* (Ridgway, 1885) | 2 | 10 | 29 |
| *Vireo bellii* (Audubon, 1844) | 4 | 10 | 30 |
| *Vireo brevipennis* (Sclater, 1858) | 2 | 10 | 30 |
| *Vireo carmioli* (Baird, 1866) | 2 | 10 | 30 |
| *Vireo cassinii* (Xantus de Vesey, 1858) | 2 | 10 | 30 |
| *Vireo chivi* (Vieillot, 1817) | 19 | 10 | 30 |
| *Vireo crassirostris* (Bryant, 1859) | 5 | 10 | 30 |
| *Vireo flavifrons* (Vieillot, 1808) | 3 | 10 | 30 |
| *Vireo flavoviridis* (Cassin, 1851) | 6 | 10 | 30 |
| *Vireo gilvus* (Vieillot, 1808) | 2 | 10 | 30 |
| *Vireo griseus* (Boddaert, 1783) | 4 | 10 | 30 |
| *Vireo gundlachii* (Lembeye, 1850) | 1 | 10 | 30 |
| *Vireo huttoni* (Cassin, 1851) | 10 | 10 | 30 |
| *Vireo hypochryseus* (Sclater, 1863) | 2 | 10 | 30 |
| *Vireo latimeri* (Baird, 1866) | 2 | 10 | 30 |
| *Vireo leucophrys* (de Lafresnaye, 1844) | 4 | 10 | 29 |
| *Vireo magister* (Baird, 1871) | 3 | 10 | 30 |
| *Vireo modestus* (Sclater, 1861) | 2 | 10 | 30 |
| *Vireo nanus* (Lawrence, 1875) | 2 | 10 | 30 |
| *Vireo olivaceus* (Linnaeus, 1766) | 7 | 10 | 30 |
| *Vireo osburni* (Sclater, 1861) | 2 | 5 | 15 |
| *Vireo pallens* (Salvin, 1863) | 2 | 10 | 30 |
| *Vireo philadelphicus* (Cassin, 1851) | 2 | 10 | 30 |
| *Vireo plumbeus* (Coues, 1866) | 2 | 10 | 30 |
| *Vireo solitarius* (Wilson, 1810) | 2 | 10 | 30 |
| *Vireo swainsoni* (Baird, 1858) | 4 | -- | -- |
| *Vireo vicinior* (Coues, 1866) | 3 | 10 | 30 |
| *Pachysylvia decurtata* (Bonaparte, 1838) | 4 | 10 | 30 |
| *Pachysylvia hypoxantha* (Pelzeln, 1868) | 3 | 10 | 30 |
| *Pachysylvia muscicapina* (Sclater & Salvin, 1873) | 3 | 10 | 28 |
| *Pachysylvia semibrunnea* (de Lafresnaye, 1845) | 1 | 10 | 30 |
| **Total for core *Vireo + Pachysylvia*** | **123** | **315** | **941** |
| **Other Vireonidae** |  |  |  |
| *Cyclarhis gujanensis* (Gmelin, 1789) | 15 | -- | -- |
| *Cyclarhis nigrirostris* (Lafresnaye, 1842) | 1 | -- | -- |
| *Hylophilus flavipes* (Lafresnaye, 1845) | 2 | -- | -- |
| *Hylophilus olivaceus* (Tschudi, 1844) | 2 | -- | -- |
| *Hylophilus pectoralis* (Sclater, 1866) | 2 | -- | -- |
| *Hylophilus poicilotis* (Temminck, 1822) | 2 | -- | -- |
| *Hylophilus semicinereus* (Sclater & Salvin, 1867) | 2 | -- | -- |
| *Hylophilus thoracicus* (Temminck, 1822) | 3 | -- | -- |
| *Tunchiornis ochraceiceps* (Sclater, 1860) | 13 | -- | -- |
| *Vireolanius leucotis* (Swainson, 1838) | 4 | -- | -- |
| *Vireolanius eximus* (Baird, 1866) | 1 | -- | -- |
| *Vireolanius melitophrys* (Bonaparte, 1850) | 4 | -- | -- |
| *Vireolanius pulchellus* (Sclater & Salvin, 1859) | 1 | -- | -- |
| *Pteruthius flaviscapis* (Temminck, 1836) | 2 | -- | -- |
| *Pteruthius rufiventer* (Blyth, 1842) | 1 | -- | -- |
| *Erpornis zantholeuca* (Blyth, 1844) | 2 | -- | -- |
| **Outgroups** |  |  |  |
| *Oriolus larvatus* (Lichtenstein, 1823) | 1 | -- | -- |
| *Pachycephala sulfuriventer* (Walden, 1872) | 1 | -- | -- |
| *Cyanocitta stelleri* (Gmelin, 1788) | 1 | -- | -- |
| *Aphelocoma californica* (Vigors, 1839) | 1 | -- | -- |
| **Total for other Vireonidae + outgroups** | **61** |  |  |
| **Total sample size** | **184** | **315** | **941** |

Sequencing methods follow Cicero *et al*. (2020). We extracted genomic DNA from frozen or buffer-preserved tissues using a modified salt extraction procedure (Miller *et al*., 1988), and PCR-amplified and sequenced four protein-coding mitochondrial genes (cyt-*b*, ND2, ATPase 8, COI) and three nuclear gene regions (intron 5 of transforming growth factor beta 2 [TGFB2] and beta-fibrinogen [FGB5], recombination activating gene RAG-1) using various combinations of primers (Table S2 in Cicero *et al*., 2020). We sequenced a total of 4,939 base pairs (3,022 bp mitochondrial DNA [mtDNA]; 1,916 nuclear DNA [nDNA]) and added mtDNA sequences from GenBank to supplement the taxon sampling. We amplified DNA in 25 µL reactions with a mixture of 2 µL dNTPs (2 mM), 2.5 µl BSA (10 mM), 1.5 µL of each primer pair (10 mM), 2.5 µL of buffer (10×) pre-mixed with MgCl2, 0.1 µL of *Taq* polymerase, 1 µL of DNA, and double-distilled water. PCR-amplification steps included an initial denaturation at 93 °C for 4 min followed by 30–35 cycles of denaturation (93 °C for 30 s), annealing (42−50 °C for 30 s), and extension (72 °C for 45 s), and a final extension at 72 °C for 5 min. Reactions had at least one negative and often a positive control, and we visualized PCR products on agarose gels stained with ethidium bromide. Following amplification, we cleaned the PCR products with Exonuclease I and Shrimp Alkaline Phosphatase (ExoSAP-IT, US Biochemical Corp.), and sequenced the purified products in both directions using Big Dye terminator chemistry v. 3.1 and an AB PRISM 3730 DNA Analyzer (Applied Biosystems). We checked and aligned all sequences using CodonCode Aligner v. 4.0.3 (CodonCode Corporation).

### Vireonidae phylogeny reconstruction

We used both Bayesian and Maximum Likelihood (ML) approaches on a concatenated dataset of the three mtDNA and four nDNA loci (total of 4,939 bp) for the full 184 samples to reconstruct a phylogeny for the family Vireonidae. We first used PartitionFinder 2 (Lanfear *et al*., 2016) to identify the best partitioning scheme and models of nucleotide substitution across the concatenated dataset; model selection was based on a corrected Akaike Information Criterion (AICc) with the search parameter set to “greedy.” Both analyses entailed partitioning the data by locus as well as by codon position for the mtDNA loci. For the Bayesian analyses we used a GTR+I+G model of nucleotide substitution for all partitions except for the FGB5 intron, which was assigned an HKY+G model. Bayesian analyses were performed in MrBayes 3.1 (Ronquist & Huelsenbeck, 2003) on the CIPRES Science Gateway (Miller *et al*., 2010). Four Markov chain Monte Carlo (MCMC) runs of four chains each were run for 100 million generations with a chain heating parameter of 0.175, trees were sampled every 5000 generations, and the first 10% of trees discarded as burn-in. Convergence of the runs was assessed in Tracer v 1.6.0 with each parameter found to have effective sample sizes (ESS) well over 200 (Rambaut *et al*., 2014). Maximum Likelihood (ML) analyses were also performed on the CIPRES Science Gateway using RAxML 8.2.4 (Stamatakis, 2014) with a GTRGAMMA model for each partition. Nodal support was estimated through 1000 iterations of the rapid bootstrapping algorithm.

We used a Bayesian consensus tree for downstream phylogenetic analyses because it had higher overall support values (more nodes with posterior probabilities > 0.95) than the Maximum Likelihood tree (more nodes with bootstrap support < 70). The consensus tree was generated using default settings, with all branch length and node values summarized and printed to the consensus tree in the MrBayes run. We retained a single individual per taxon for the 29 *Vireo* species and four *Pachysylvia* species for which we obtained sequence data. Our phylogenetic reconstructions indicated that most species were monophyletic, and we selected a random individual corresponding to the same subspecies for which we had song data. The one exception was within the *Vireo olivaceus* clade, where *V. flavoviridis, V. magister,* and *V. altiloquus* were polyphyletic with respect to *V. olivaceus* and *V. chivi.* To account for this issue, we selected a single individual per species that would produce a tree topology consistent with a RADseq phylogenetic analysis of this clade (Battey & Klicka, 2017). After pruning the phylogeny, we transformed the tree so it was ultrametric using the chronos function in the R (R Core Team 2026) package ape v5.4.1 (Paradis & Schliep, 2019) before conducting downstream phylogenetically-controlled analyses. Because we collected all of the data prior to the split of *V. swainsoni and V. gilvus* (Chesser *et al*., 2025), *V. swainsoni* was not included in the ultrametric tree nor in downstream analyses.

#### Non-vocal traits

We collected data on the following non-vocal traits for each *Vireo* and *Pachysylvia* species retained in the pruned tree (Supplemental Tables S2 and S3; see sources below): (1) eye pattern described as ringed (including broken ring), spectacled, or lined; (2) presence or absence of wing bars; (3) mean bill length–culmen to tip (mm); (4) mean bill length–nares to tip (mm); (5) mean bill width (mm), (6) mean bill depth (mm); (7) tarsus length (mm); (8) mean body mass (grams); (9) habitat preference; (10) foraging ecology; (11) migratory behavior; (12) minimum latitude of the breeding range (degrees); (13) maximum latitude of the breeding range (degrees); (14) centroid latitude of the breeding range (degrees); (15) breeding range size (square kilometers); and (16) island endemism. Supplemental Table S2 also includes information on breeding distribution and habitat code(s) for each species.

We assessed eye pattern and wing bars using published taxon descriptions and illustrations (Hamilton, 1962; Winkler *et al*., 2020) as well as photos archived online at the Macaulay Library, Cornell Lab of Ornithology (https://www.macaulaylibrary.org). For two species (*V. latimeri* and *V. vicinior*), wing bar categorizations differed from those of Hamilton (1962). This discrepancy may be due to methodological differences (we assessed the trait on adults only) or because we had wider access to photos of each species in different life stages and seasons via the photo archives. We sourced mean bill measurements, tarsus length, and body mass from the AVONET dataset (Tobias *et al*., 2022; file AVONET2_eBird, downloaded from https://opentraits.org/datasets/avonet.html). Both tarsus length and body mass reflect overall body size (Freeman & Jackson, 1990) and have been invoked as a predictor of songs in other systems (e.g., Demery *et al*., 2021; Porzio *et al.,* 2024).

For ecological and behavioral data, we relied on information from Vireonidae species accounts in Birds of the World (Winkler *et al.,* 2020) and previous categorizations (Hamilton, 1958; Hamilton, 1962). Using those resources, we generalized habitat into four main categories and then assigned species to one or more habitat codes depending on their range of breeding habitat usage: mangrove (MAN), scrub (SCR, also known as shrubland), temperate forest (TMF, including deciduous, coniferous, mixed, and oak-pine forest), and tropical and subtropical forest (STF, including lowland, montane, cloud, and rainforests). For statistical analyses we categorized habitat preferences as either open, closed, or generalist: open habitat species occupy scrub exclusively, closed habitat species occur primarily in forests and/or mangroves, and generalist species may use either closed or open habitats. We also classified the foraging ecology of each species as arboreal, thicket, or variable by assessing the canopy level used most frequently for foraging (Hamilton, 1958; Hamilton, 1962). Migratory behavior was classified as either non-migratory, partially migratory (some populations are migratory and others are non-migratory), or migratory. Finally, we sourced geographic variables (minimum latitude, maximum latitude, centroid latitude, range size) for each species’ breeding range from the AVONET dataset (Tobias *et al.,* 2022).

Because some analyses (e.g., D-statistic; Orme *et al.,* 2018) require binary variables, we collapsed several traits into two states as follows: (1) eye pattern–spectacled was combined with ringed (two state: ringed and lined); (2) habitat preference–generalist was grouped with open (two state: open and closed); (3) foraging ecology–variable was grouped with thicket (two state: arboreal and not arboreal); and (4) migratory behavior–partially migratory species were considered migratory (two state: migratory and not migratory); in cases where some subspecies are migratory and others are resident, we classified migratory behavior according to the taxon represented in our phylogenetic analysis (nominate subspecies).

#### Song traits

Our study presents novel data on song traits in *Vireo-Pachysylvia*, with measurements taken from 315 recordings of species included in our phylogenetic analyses (10 individuals per species when possible; Table 1, Supplemental Tables S2 and S4). Recordings were sourced in 2020-2022 from Arctos (Museum of Vertebrate Zoology collection, https://arctos.database.museum), Xeno-canto (https://www.xeno-canto.org), and Macaulay Library (Cornell University, https://www.macaulaylibrary.org). For polytypic species, we downloaded recordings for the nominate subspecies based on the established taxonomy at the time. If recordings were not identified to subspecies, we used the known breeding distribution of subspecies as published in the Clements Checklist (Clements *et al*., 2025; accessed in 2020) and Birds of the World (Winkler *et al*., 2020) to assign assumed subspecies identification based on the location of the recording and noted when this assumption was made. Because *V. swainsoni* was split from *V. gilvus* (Chesser *et al.,* 2025) after all songs were analyzed for this study, *V. swainsoni* songs were not included. Although intraspecific song variation is clearly important for understanding the evolutionary history of species divergence–e.g., differences in song along with morphology, ecology, and genetics were used as the basis for splitting *V. swainsoni* from *V. gilvus*, a quantitative analysis of intraspecific song variation for all of the species analyzed here was beyond the scope of our study. Songs were downloaded prior to the phylogenetic analyses, and thus the three species later shown to be polyphyletic (*V. flavoviridis, V. magister,* and *V. altiloquus*) were represented by recordings of the nominate subspecies while the tips retained in the ultrametric tree corresponded to the topology from Battey & Klicka (2017).

Recordings with high quality sound were prioritized (rated A or B on Xeno-canto, and rated 3, 4, or 5 stars on Macaulay Library). Exceptions were made for species with fewer than 10 recordings available across the three song database sites that we used, as was the case for *V. osburni*. Additional selection criteria included clarity and length of recording. Whenever possible, we selected recordings from a variety of locations within the breeding range of the species or subspecies to increase the diversity of songs. We avoided using recordings collected by the same person, at the same location, or on the same date to ensure that each recording represented a different individual. We could not control for recording equipment or anthropogenic noise because our recordings were sourced from online databases and collected by many individuals spanning multiple decades, but previous research has shown that temporal and spectral features of songs are robust to such differences (Derryberry, 2007).

Three songs from each recording were saved as separate files in wav format using the Labels function in Audacity® version 2.4.2 (Audacity Team, 2021). We defined “song” as a vocalization composed of one or more notes visible on the spectrogram and waveform that were separated from other vocalizations by at least 0.5 seconds (Mejías *et al*., 2020). We defined “note” as one continuous trace on the spectrogram (Wei *et al*., 2017). When a recording contained more than one song type, diverse songs were selected to maximize the variation represented within our sample. For recordings with significant background noise or overlapping songs from other species or individuals, we selected the three clearest songs when visualized on a spectrogram to ensure accurate measurement in RavenPro v. 1.5 (Bioacoustics Research Program, 2017).

We first processed all song recordings using Audacity® version 2.4.2 (Audacity Team, 2021), which involved applying a high pass filter at 1200 Hz with a 6 dB rolloff to remove low-frequency anthropogenic noise. If the lowest visible frequency on the spectrogram was below 1200 Hz, the high pass filter was reduced accordingly. For recordings with substantial background noise that prevented the accurate measuring of songs in RavenPro, we used additional functions (high-pass filtering, noise reduction, or low-pass filtering depending on the background noise) to increase the clarity of the recording. We then normalized clipped songs to −1.00 dB using the Audacity® macros function for batch-editing audio files and exported the songs as wav files.

We used RavenPro version 1.5 (Bioacoustics Research Program, 2017) to record 11 measurements from spectrograms generated for each wav file (Supplemental Table S2): (1) total song length (delta time) in seconds; (2, 3) low (5%) and high (95%) frequency in Hz, measured as the mean low and high frequencies that include 90% of the song’s energy, respectively; (4) center frequency in Hz, i.e., the point at which the energy in the selection is divided into two equal intervals; (5) peak frequency in Hz, i.e., the frequency at which maximum power occurs in the selection; (6) frequency range (bandwidth 90% in Hz), measured as the difference between the 5% and 95% frequencies; (7, 8) PFC minimum and maximum frequency (lowest and highest point, respectively) on the Peak Frequency Contour trace of the spectrogram, in Hz; (9) PFC number of inflection points (number of times the slope of the PFC changes sign); (10) total number of notes per song, determined visually; and (11) number of unique note types, also determined visually. We used RavenPro’s Peak Frequency Contour (PFC) capabilities for the PFC measurements. Occasionally we encountered some interference from background noise that affected the accuracy of PFC minimum frequency and, less often, PFC maximum frequency measurements. Thus, we kept track of those data points and removed them from our analyses. In addition, we added a 12^th^ variable–ratio of unique note types, a metric of song complexity–calculated as the number of unique note types divided by the total number of notes per song. For example, a song with three notes that are all unique received a ratio of 1 while a song with six notes of which three are unique received a ratio of 0.5. We counted a trill-like song element as a single note because it was difficult to distinguish the number of individual spectrogram traces within a trill. Because the same individual (LNMS) performed all of the note counting, we assumed that any potential bias in what was perceived as an individual note remained consistent throughout all song measurements. For statistical analysis, we averaged the measurements among individuals to obtain one set of song variables per species. To visualize song patterns across the phylogeny, we used the contMap functions in the R package Phytools v2.5.2 (Revell, 2024).

#### Statistical analyses

Supplemental Table S3 summarizes the traits (continuous, discrete multi-state, discrete binary) and the statistical analyses that we performed on each set of traits to address our three primary questions: (1) Do traits historically used to infer species relationships in vireos (Hamilton, 1962) show phylogenetic signal or lability? (2) Are morphological, ecological, behavioral, and/or geographic traits associated with song variation across the lineage? (3) What does the ancestral reconstruction of traits reveal about patterns of evolution within this group of vireonids? All analyses were conducted using R v4.5.2 (R Core Team, 2026).

We tested for phylogenetic signal in continuous song and morphologic variables (11 song measurements from spectrograms, bill length, bill width, bill depth, tarsus length, body mass) using the function phylosig() in Phytools v2.5.2 (Revell, 2024). This calculates Blomberg’s K (Blomberg *et al*., 2003) and Pagel’s λ (Pagel, 1999), with p-values testing the null hypothesis of random trait variation (i.e, no phylogenetic signal) against a Brownian motion model of trait evolution (Műnkeműller *et al*., 2012); both tests were run with 1000 simulations. The p-value for Blomberg’s K is calculated from a randomization test, whereas the p-value for Pagel’s λ is calculated from a likelihood ratio test (Revell, 2012). Blomberg’s K = 1 corresponds to expectations under Brownian motion, whereas K < 1 indicates less phylogenetic signal than expected under that model and K > 1 indicates greater signal than expected. Pagel’s λ measures phylogenetic dependence of traits, with λ = 0 corresponding to phylogenetic independence and λ = 1 corresponding to trait structure expected under Brownian motion. In general, λ = 1 is interpreted as evidence of strong phylogenetic conservatism (Pearse *et al*., 2025).

We also tested for phylogenetic signal in discrete binary traits (eye pattern, wing bars, habitat preference, foraging ecology, migratory behavior) using the function phylo.d() in caper v1.0.1 (Orme *et al*., 2018). This method calculates the D statistic for binary traits on a phylogenetic tree and returns two p-values using an equal number of permutations: one comparing the observed trait values to randomly shuffled traits along the same topology, and the other comparing observed traits to simulations of trait evolution under a Brownian motion model (Fritz & Purvis, 2010); we ran this analysis with 1000 permutations for each binary trait in our dataset. In general, values of D that are close to or less than zero indicate stronger phylogenetic signal (i.e., the trait is highly conserved; Fritz & Purvis, 2010).

To examine the associations between song and morphological, ecological, behavioral, and/or geographic traits across the clade, we performed a series of phylogenetically-controlled analyses. We first condensed song and morphological variation to the primary axes by running two phylogenetically-informed principal components analysis (phyl.PCA in Phytools; Revell, 2009): 1) principle components of 11 song variables measured from spectrograms (centered and scaled), which reduced song dimensionality while accounting for highly variable song types and phylogenetic relatedness in different clades; and 2) principle components of four bill measurements plus tarsus length and mass (all variables log-transformed, centered, and scaled), which likewise reduced morphological dimensionality while accounting for collinearity between variables and capturing the maximum variance.

We then ran a series of phylogenetic generalized linear mixed models (Ives & Helmus, 2011) using the function pglmm_compare in phyr v 1.1.3 (Ives *et al*., 2023). We tested the effects of morphology PC1, habitat preference, foraging ecology, migratory behavior, geography (centroid latitude, log-transformed range size), and island endemism on song PC1. We used forward variable selection to reduce overfitting and applied the parameters family = Gaussian and REML = FALSE, sequentially testing the effect of adding additional traits to the model. Because prior analysis across the entire Vireonidae showed that morphology is an important driver of song variation (Mejías *et al*., 2020), we started with morphology PC1 in the initial model. Using the Akaike Information Criterion (AIC), we evaluated the fit of each successive model by calculating its relative likelihood and Akaike weight.

We also generated box plots to visualize differences in song PC1, song PC2, morphology PC1, and morphology PC2 between island endemic and non-endemic species. In addition, we explored whether differences in foraging ecology affect song PC1 or minimum frequency for island endemic and non-endemic species. We added minimum frequency because exploratory analyses found a relationship between foraging ecology and minimum frequency that was not reflected in our pglmm models. Furthermore, we explored whether the ratio of unique note types differed between endemic and non-endemic species. We ran a phylogenetic Analysis of Variance in Phytools function phylANOVA to test for significance.

Finally, we used the Phytools function fitMk with equal rates (ER), symmetric (SYM), and all-rates-different (ARD) models to estimate ancestral character states of five discrete traits (eye pattern, wing bars, habitat preference, foraging ecology, migratory behavior) on the *Vireo-Pachysylvia* phylogeny. We compared the Akaike weights of the three models for each trait and retained the one with the best support (i.e., the highest Akaike weight). If the three different models for a trait had similar support, we averaged the model to estimate the ancestral state reconstruction. We used the best-supported or averaged model to compute both marginal and joint ancestral states at the nodes using the function ancr, although only marginal states are presented.

## RESULTS

### Phylogenetic relationships

The family Vireonidae is monophyletic in both the Bayesian and RaxML analyses of our concatenated dataset (Fig. 2; see full trees presented in Supplemental Fig. S1 and Fig. S2). These analyses support a sister relationship between *Erpornis* and core Vireonidae, with *Pteruthius* sister to that clade. Within core Vireonidae, Bayesian analysis recovered a topology that splits *Hylophilus* from all other taxa, followed by *Cyclarhis* and then *Vireolanius* as sister to other members of the family. In contrast, RAxML recovered an early but poorly supported divide between a clade containing *Vireolanius*, *Hylophilus*, and *Cyclarhis*, and a clade containing *Tunchiornis* (previously *Hylophilus*) *ochraceiceps*, *Vireo*, and *Pachysylvia* (Fig. 2).

**Figure 2.**
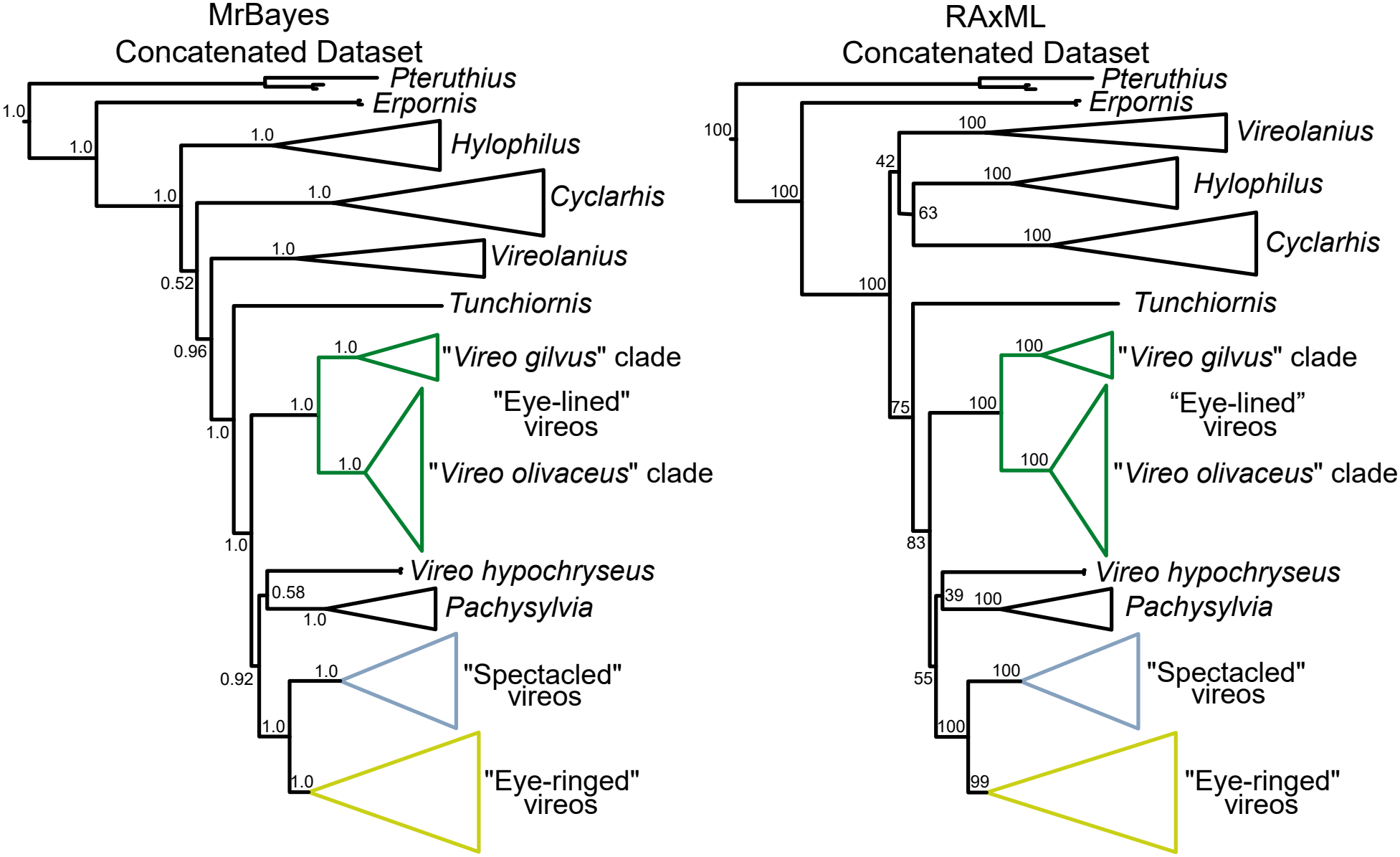
Phylogeny for the family Vireonidae generated by Bayesian (left) and Maximum Likelihood (right) methods. Node labels refer to posterior probabilities (mrBayes) or bootstrap support (RAxML). Major clades have been collapsed to illustrate higher-level taxonomic uncertainties.

The genus *Vireo* is split into three groups that conform generally to phenotypic traits: eye-lined, eye-ringed, and spectacled vireos (Fig. 2 and Fig. 3). However, two eye-ringed species (*V. huttoni* and *V. vicinior*) fall out as sister to spectacled vireos and outside of the main eye-ringed clade; this result is well-supported (100%) in both our Bayesian and RAxML trees; we group those two species into the “spectacled” clade in all figures although they are phenotypically eye-ringed. We also found strong support for a close relationship between *Pachysylvia* and *Vireo*, although the precise relationship of *Pachysylvia* to other vireos is not well-resolved. The phylogeny places *Pachysylvia* as sister (albeit with low support) to *V. hypochryseus*, an eye-lined vireo that falls outside of other eye-lined species and is treated within the genus *Pachysylvia* by some taxonomies (BirdLife International, https://www.birdlife.org). Most of the relationships among *Vireo* species are well-supported and concordant between the two phylogenetic approaches. However, two species complexes show discordance between the different phylogenetic methods. First, *V. gilvus* is sister to *V. leucophrys* and *V. philadelphicus* in the Bayesian analyses, but *V. philadelphicus* is sister to *V. gilvus* and *V. leucophrys* in the RAxML analyses. Second, Bayesian analyses show *V. plumbeus* as sister to *V. cassinii* and *V. solitarius*, but RaxML instead found *V. solitarius* to be sister to the other two species.

**Figure 3.**
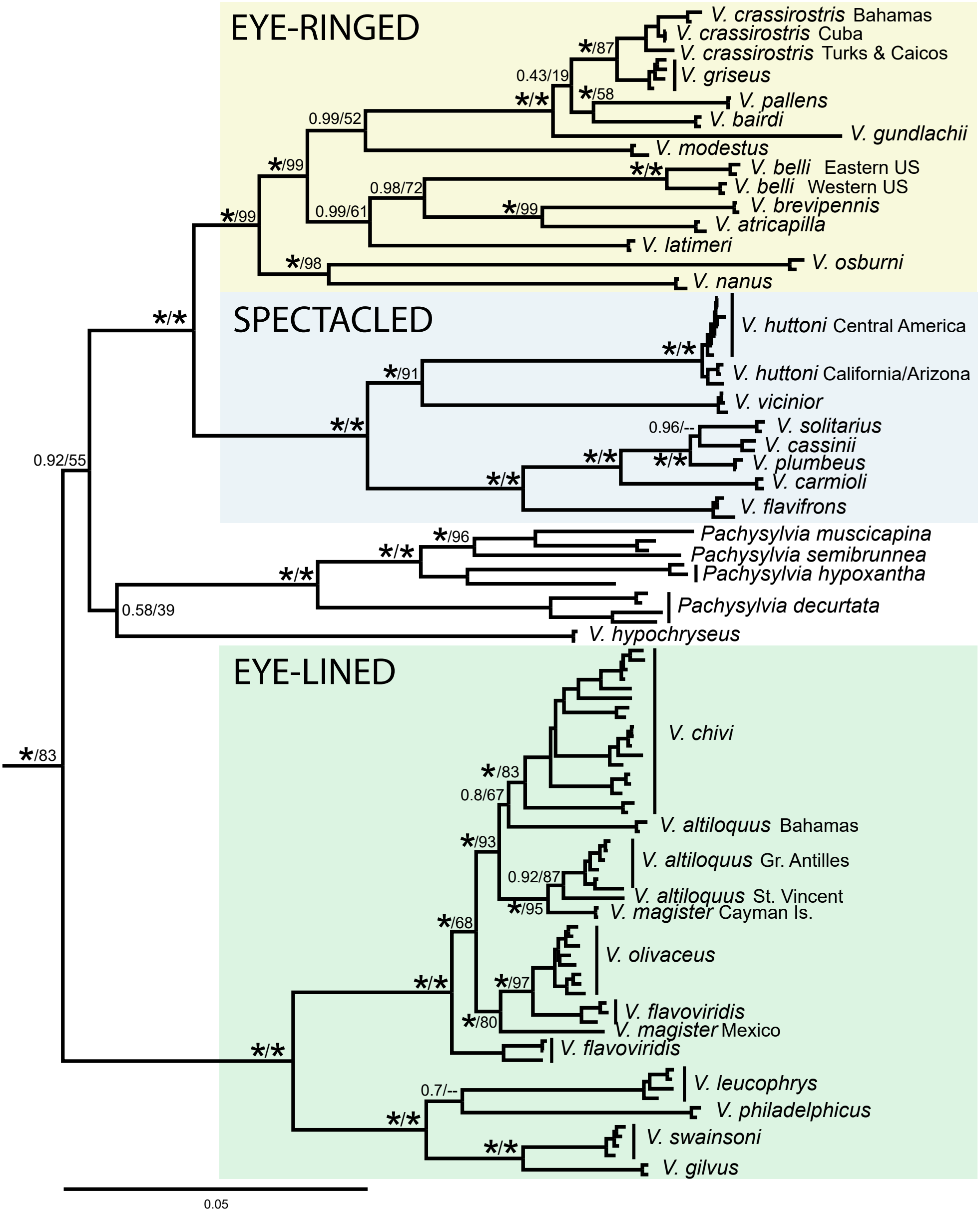
Bayesian phylogenetic tree for *Vireo*, with *Pachysylvia* nested within the genus. Major nodes are labeled with Bayesian posterior probability (left of slash) and RAxML bootstrap support values (right of slash). Asterisks denote 100 percent support. Shaded boxes are color-coded by clade: eye-ringed (yellow), spectacled (blue), and eye-lined (green).

Additionally, *V. flavoviridis, V. magister,* and *V. altiloquus* were found to be polyphyletic within the “*V. olivaceus*” clade in both the Bayesian and RaxML trees. Samples of *V. flavoviridis* fall into two groups, with one as sister to *V. olivaceus* and the other sister to the entire clade containing *V. magister*, *V. olivaceus*, *V. altiloquus*, and *V. chivi*. We also found a split between Mexico and Grand Cayman Island populations of *V. magister*; our Mexican sample is sister to *V. flavoviridis* plus *V. olivaceus* whereas the Grand Cayman sample is sister to *V. altiloquus.* Finally, *V. altiloquus* from the Bahamas is sister to *V. chivi* whereas all other samples of *V. altiloquus* fall out (along with *V. magister* from the Cayman Islands) in a separate Caribbean clade.

Our analyses also confirmed the placement of island endemic vireos in the eye-ringed clade and clarified their relationships with 98-100% posterior probability: *V. nanus* (Hispaniola) *and V. osburni* (Jamaica) are sister taxa, albeit separated by a long branch; *V. latimeri* (Puerto Rico) is sister to a clade containing *V. atricapilla, V. belli,* and *V. brevipennis*; *V. modestus* (Jamaica) is sister–also connected by a long branch–to a clade containing *V. crassirostris*, *V. griseus, V. pallens*, *V. bairdi* (Cozumel Island), and *V. gundlachii* (Cuba); and *V. bairdi* and *V. pallens* are sister taxa. Although we found strong support for the placement of *V. gundlachii* in that clade, its relationship to other species is not resolved.

### Phylogenetic signal

Blomberg’s K and Pagel’s λ provide different measures of phylogenetic signal in continuous traits (Table 2). Although the majority of traits we examined show values that deviate significantly from zero (null hypothesis of no phylogenetic signal), the magnitude of the values varies between the two statistics. For the song measurements, Blomberg’s K returned significant deviations from zero for all traits whereas only a subset of traits are significant by Pagel’s λ (Table 2). The traits with the strongest phylogenetic signal include song length (K = 0.786, λ = 1.015), high frequency (K = 0.655, λ = 1.082), frequency range (K = 0.811, λ = 1.079), and number of total notes (K = 1.012, λ = 1.083) and unique notes per song (K = 0.684, λ = 1.080; see Fig. 4). All morphological measurements are significantly different from zero, with the strongest phylogenetic signal seen in bill length-nares (K = 0.969, λ = 1.042), bill width (K = 0.760, λ = 1.030), and body mass (K = 0.849, λ = 1.001).

**Figure 4.**
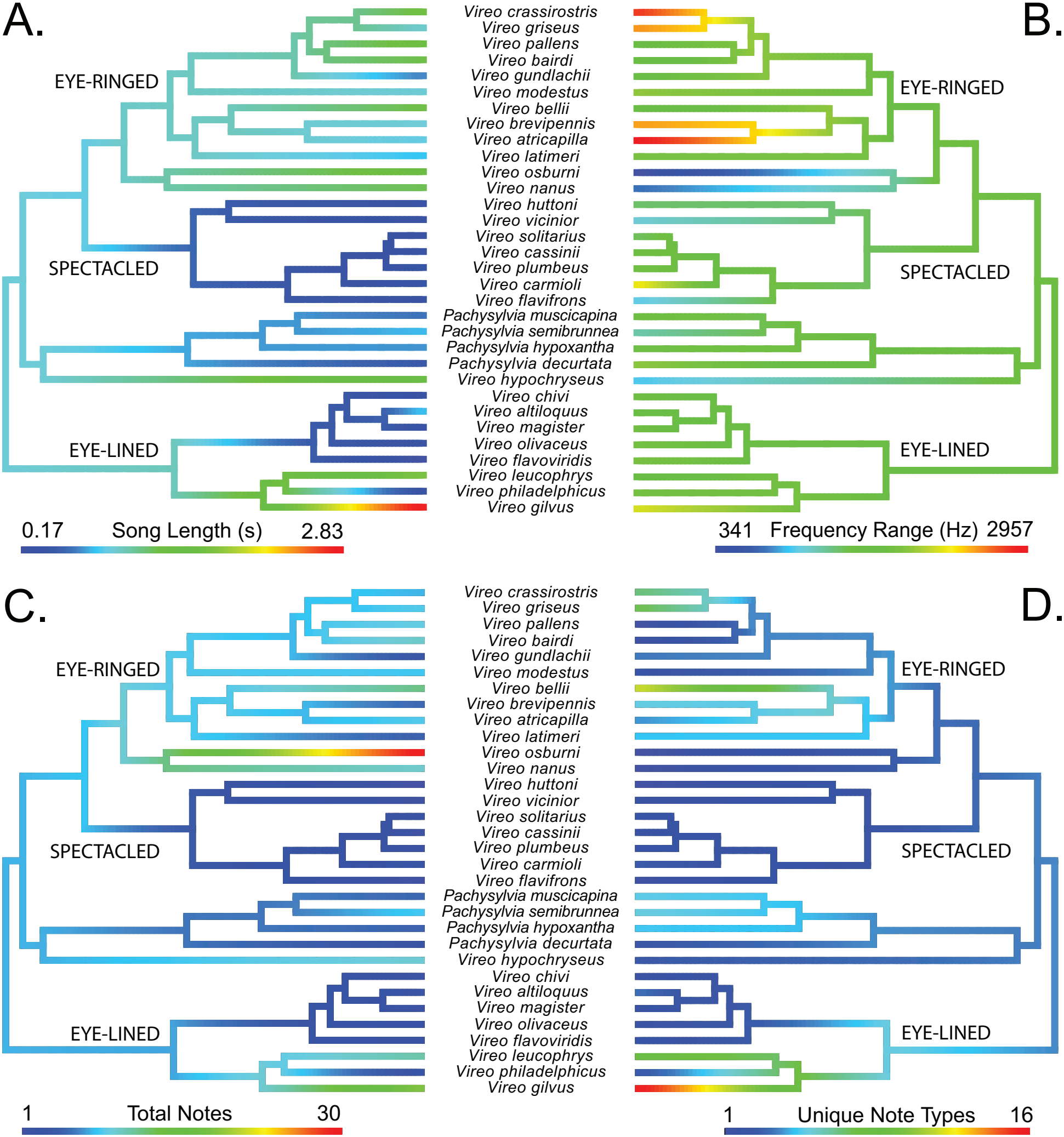
Color contour maps of four song variables with strong phylogenetic signal: A, song length; B, frequency range; C, total number of notes per song; D, number of unique note types per song. See Table 2 for Blomberg’s K and Pagel’s λ values and their significance.

**Table 2.** Phylogenetic signal for continuous song and morphological traits. Asterisks reflect significance as follows: * *P* ≤ 0.05, ** *P* ≤ 0.01, *** *P* ≤ 0.001. The p-value for these statistics indicates whether K or λ are significantly different from zero.

| Trait | Blomberg's K | Pagel's λ |
|---|---|---|
| Song Length | 0.786** | 1.015** |
| Low (5%) Frequency | 0.625* | 0.632 |
| Center (50%) Frequency | 0.553* | 0.709 |
| High (95%) Frequency | 0.655** | 1.082* |
| Peak Frequency | 0.555* | 0.713 |
| Frequency Range | 0.811*** | 1.079*** |
| PFC Minimum Frequency | 0.651** | 0.573* |
| PFC Maximum Frequency | 0.596* | 1.038 |
| PFC Number of Inflection Points | 0.584* | 0.554 |
| Total Number of Notes | 1.012** | 1.083*** |
| Number of Unique Notes | 0.684* | 1.080** |
| Bill length (culmen to tip) | 0.571* | 0.491* |
| Bill Length (nares to tip) | 0.969*** | 1.042*** |
| Bill Width | 0.760** | 1.030** |
| Bill Depth | 0.682** | 0.928* |
| Tarsus Length | 0.907*** | 0.777*** |
| Body Mass | 0.849*** | 1.001*** |

Four of the five discrete traits have values of D close to or less than zero (Table 3), indicating phylogenetic non-randomness. Eye pattern shows the strongest deviation from expectations based on a phylogenetically random distribution (D = −1.819), and both eye pattern and wing bars appear to follow a Brownian pattern of evolution. Migratory behavior has a strongly positive value of D (0.734), indicating low phylogenetic signal, and appears to be neither phylogenetically conserved (Brownian model) nor randomly distributed.

**Table 3.** Phylogenetic signal for discrete binary traits (see text and Table S3 for descriptions). Probabilities of D were generated with 1000 permutations: the first comparing the observed trait values to randomly shuffled traits along the same topology, and the other comparing observed traits to simulations of trait evolution under a Brownian motion model. Asterisks reflect significance as follows: * *P* ≤ 0.05, ** *P* ≤ 0.01, *** *P* ≤ 0.001.

| Trait | Estimated D | Probability of D (random) | Probability of D (Brownian) |
|---|---|---|---|
| Eye pattern | -1.819 | 0.000*** | 0.998*** |
| Wing bars | -1.064 | 0.000*** | 0.972* |
| Habitat preference | 0.047 | 0.007** | 0.458 |
| Foraging behavior | -0.713 | 0.001*** | 0.921 |
| Migratory behavior | 0.734 | 0.213 | 0.065 |

### Trait associations with song in the *Vireo-Pachysylvia* lineage

In our phylogenetic PCAs, song PC1 explains 46% of the total song variance and is driven by measurements of song frequency; song PC2 explains an additional 27% of the variance and is driven by song length, Peak Frequency Contour (PFC) number of inflection points, and number of unique note types (Supplemental Table S5). Morphology PC1 largely reflects bill dimensions (more negative values indicate larger bills) and accounts for 66% of the total variance, while PC2 mainly reflects tarsus length relative to mass (more positive values indicate longer tarsi) and accounts for 15% of the variance (Supplemental Table S5).

Phylogenetic generalized linear mixed models using forward variable selection resulted in nine models (Table 4) for the association of song PC1 versus morphology PC1, habitat preference, foraging ecology, migratory behavior, geography (centroid latitude, range size), and/or island endemism. Morphology PC1 was highly significant in all models. Other significant variables when tested individually along with morphology PC1 include thicket foraging (*P* = 0.037) and island endemism (*P* = 0.004). The model that included habitat preference, on the other hand, performed the worst of all nine models. Forward variable selection produced two nearly equally-weighted models (ΔAIC = 0.03; Akaike weights = 0.36397 and 0.36947, respectively): Model 8 = morphology PC1 (Z-score = 4.952, *P* = 7.34e-07) + centroid latitude (Z-score = −2.337, *P* = 0.019) + island endemism (Z-score = −3.283, *P* = 0.001); Model 9 = morphology PC1 (Z-score = 5.299, *P* = 1.161e-07) + centroid latitude (Z-score = −2.044, *P =* 0.041) + island endemism (Z-score = −2.343, *P* = 0.019) + foraging ecology (thicket foraging: Z-score = −1.898, *P* = 0.058, variable foraging: Z-score = 0.603, *P* = 0.547). Both best-fit models had a ΔAIC of ∼2.5 from the next best model (morphology PC1 + foraging ecology). In all models, bill size had an inverse relationship with song PC1, where increasing size was correlated with lower frequency songs. Centroid latitude also had a negative relationship with song PC1, where song frequency decreased as latitude increased. Likewise, island endemism was correlated with lower values of song PC1, with endemic species tending to have lower frequency songs compared to non-endemics.

**Table 4.** Phylogenetic generalized linear mixed models for song PC1 versus morphological, ecological, behavioral, and geographic variables. Relative likelihoods were estimated from the formula *e*^−ΔAIC/2^ where *e* (Euler’s number) is approximately equal to 2.71828. Akaike weight, calculated as each model’s relative likelihood divided by the sum of all relative likelihoods (∑ = 2.70654), were used to compare the different models. The significance of the variables in each model is indicated by asterisks: * = *P* ≤ 0.05, ** *P* ≤ 0.001, *** *P* ≤ 0.0001.

| Model # | Variable | AIC | ΔAIC | Relative likelihood | Akaike weight |
|---|---|---|---|---|---|
| 1 | Morphology PC1*** | 131.33 | 5.98 | 0.05029 | 0.01858 |
| 2 | Morphology PC1*** + Habitat Preference (open, closed, generalist) | 134.83 | 9.48 | 0.00874 | 0.00323 |
| 3 | Morphology PC1*** + Foraging Ecology (arboreal, thicket*, variable) | 127.84 | 2.49 | 0.28794 | 0.10639 |
| 4 | Morphology PC1*** + Migratory Behavior (migratory, partially migratory, non-migratory) | 131.97 | 6.62 | 0.03652 | 0.01349 |
| 5 | Morphology PC1*** + Centroid Latitude | 130.26 | 4.91 | 0.08586 | 0.03172 |
| 6 | Morphology PC1*** + Range Size | 132.15 | 6.80 | 0.03337 | 0.01233 |
| 7 | Morphology PC1*** + Island Endemism** | 128.42 | 3.04 | 0.21871 | 0.08081 |
| 8 | Morphology PC1*** + Centroid Latitude* + Island Endemism** | 125.38 | 0.03 | 0.98511 | 0.36397 |
| 9 | Morphology PC1*** + Foraging Ecology (arboreal, thicket, variable) + Centroid Latitude* + Island Endemism* | 125.35 | 0.00 | 1.00000 | 0.36947 |

Finally, our visual assessments of song and morphologic variation among island endemic *Vireo* species highlight interesting patterns (Supplemental Figs. S3 and S4). Song PC1 and PC2 did not vary significantly between island endemics and non-endemics, although two island endemics (*V. osburni* and *V. nanus*) sing notably lower frequency songs compared to all other species (Supplemental Fig. S3A). While arboreal foragers had marginally insignificant (*P* = 0.058) higher song PC1 than thicket foragers in pglmm model 9, arboreal foragers did have higher *minimum* frequencies than non-arboreal foragers (phylogenetic ANOVA *P* = 0.037, Supplemental Fig. S3C). None of the island endemic species we assessed were arboreal foragers, which corresponds to their placement in the eye-ringed clade. Island endemic species differed significantly from non-endemic species in morphology PC2, reflecting longer tarsi relative to body mass (Supplemental Fig. S3F), as well as in the ratio of unique note types (Supplemental Fig. S4; F = 12.851, *P* = 0.009). Specifically, four of the six endemic species sing less complex songs (fewer unique notes relative to total notes) compared to other species across the *Vireo-Pachysylvia* clade. These include *V. modestus* (Jamaica), *V. bairdi* (Cozumel)*, V. nanus* (Hispaniola), and *V. osburni* (Jamaica), which are all eye-ringed but do not cluster together in the phylogeny. The two other island endemics for which we have data (*V. gundlachii*, Cuba; *V. latimeri*, Puerto Rico) do not show that pattern. *Vireo osburni* is especially distinct in that it sings a long, simple, trill-like song with the same note repeated (see spectrogram in Fig. 1B). Because *V. osburni* is an outlier that has a very different song type compared to the others, we ran the phylogenetic ANOVA with that taxon removed to see if it was driving the pattern; the association between song complexity and island endemism persisted (F = 7.900, *P* = 0.034).

### Ancestral state reconstructions

Ancestral state reconstructions allowed us to examine trait evolution in more detail across the *Vireo-Pachysylvia* lineage. The different models (ER, SYM, ARD) for each trait and their respective AIC and Akaike weight values are given in Supplemental Table S6. For eye pattern, the equal rates model was the most well-supported (Akaike weights: ER = 0.966, SYM = 0.034, ARD = 0.000). This result (Fig. 5) suggests that the common ancestor of *Vireo* plus *Pachysylvia* was most likely eye-lined, with the ringed pattern evolving in the clade containing spectacled vireos, eye-ringed vireos, *V. hypochryseus* (the only eye-lined species in the clade), and *Pachysylvia*. Spectacled vireos subsequently elaborated on this pattern by evolving a bolder and connected ring around the eyes. For presence or absence of wing bars, the ER and SYM models had equal and higher support than the ARD model (Akaike weight = 0.394 versus 0.213, respectively). Wing bars evolved in the ancestor to eye-ringed and spectacled vireos, with subsequent independent losses in three species (*V. brevipennis, V. latimeri, V. osburni*); no species of eye-lined vireo or greenlet have wing bars (Fig. 6). The model results for foraging ecology were less clear, with all three models showing similar Akaike weights (ER = 0.325, SYM = 0.376, ARD = 0.298). For this reason, we produced an average model which strongly supported arboreal foraging as the ancestral state (Fig. 7). The transition to thicket or variable foraging occurs almost exclusively in eye-ringed vireos. While spectacled vireos are primarily arboreal foragers with the exception of *V. carmioli* (variable forager), the two eye-ringed species allied with spectacled vireos differ in that *V. huttoni* forages arboreally and *V. vicinior* forages in thickets. In examining habitat preference, SYM was the most well-supported model (ER = 0.192; SYM = 0.747; ARD = 0.061). Unsurprisingly, closed habitats appear to be the ancestral state for eye-lined and spectacled clades that forage arboreally; eye-ringed thicket foragers, on the other hand, are much more variable in their habitat preference (Supplemental Fig. S5).

**Figure 5.**
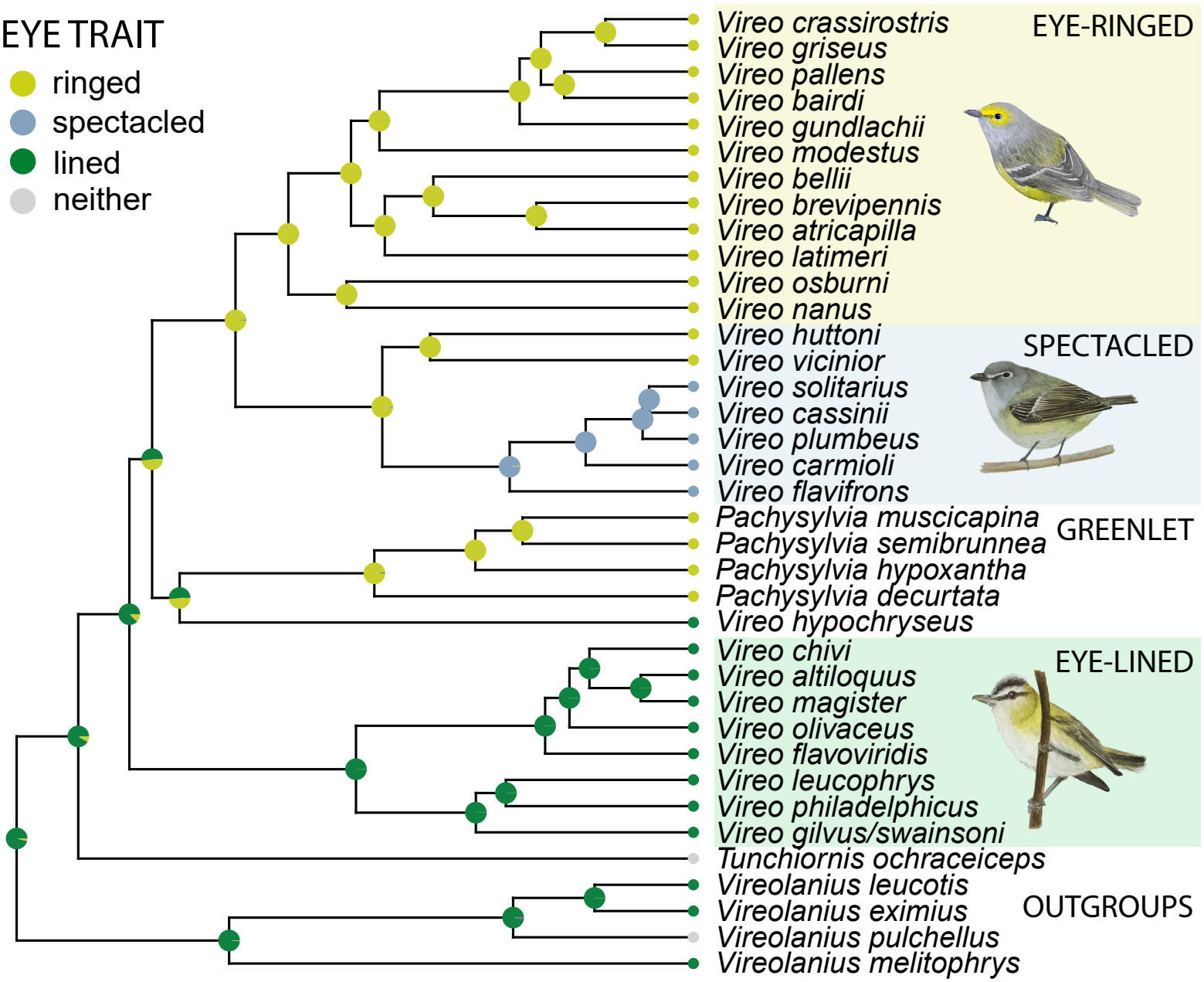
Ancestral state reconstruction of eye traits using an ER model. Marginal states are shown on internal nodes. Shaded boxes are color-coded by clade: eye-ringed (yellow), spectacled (blue), and eye-lined (green). Original illustrations by Linnea Schaefer.

**Figure 6.**
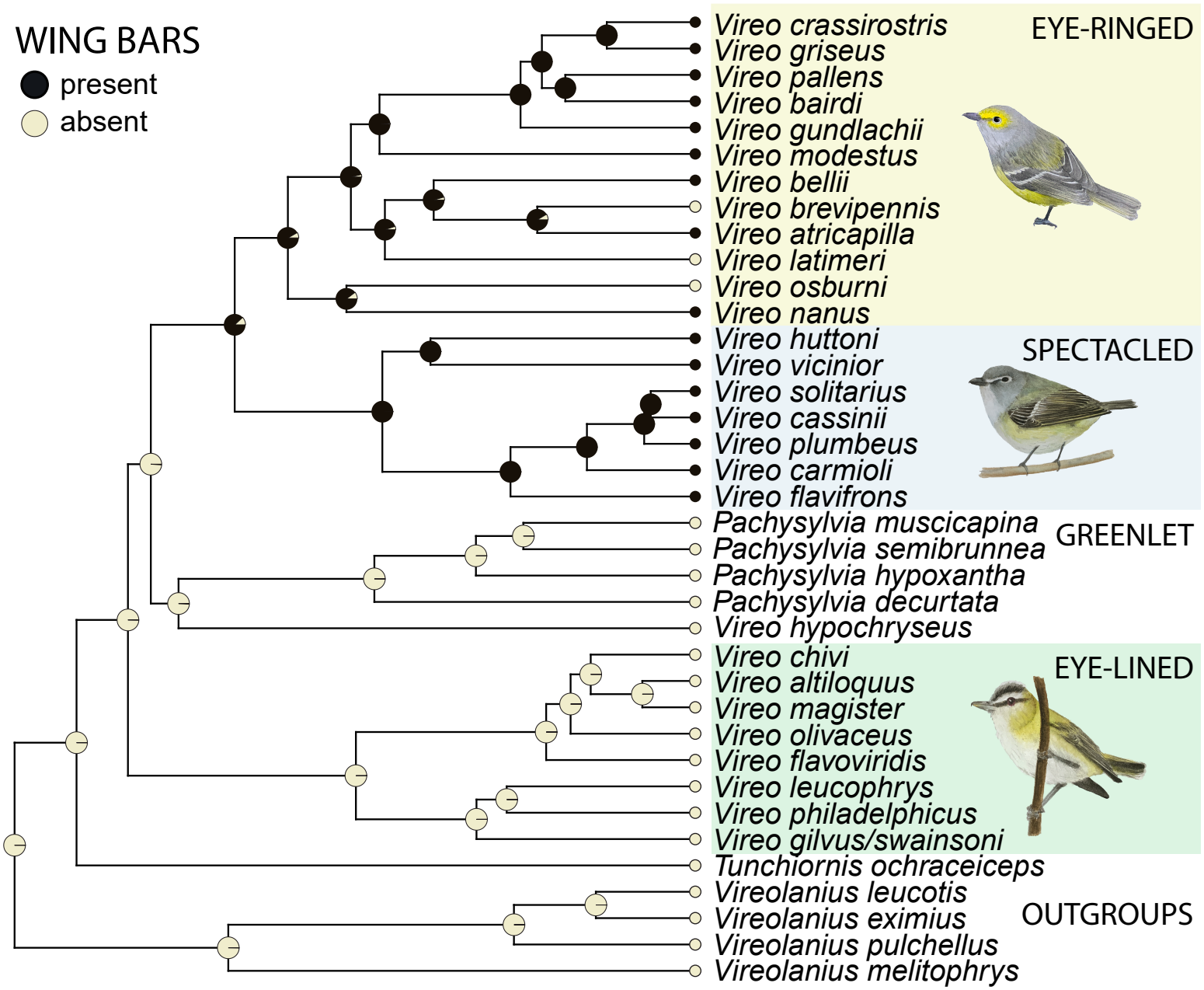
Ancestral state reconstruction of wing bar presence or absence using an ER model. Marginal states are shown on internal nodes. Shaded boxes are color-coded by clade: eye-ringed (yellow), spectacled (blue), and eye-lined (green). Original illustrations by Linnea Schaefer.

**Figure 7.**
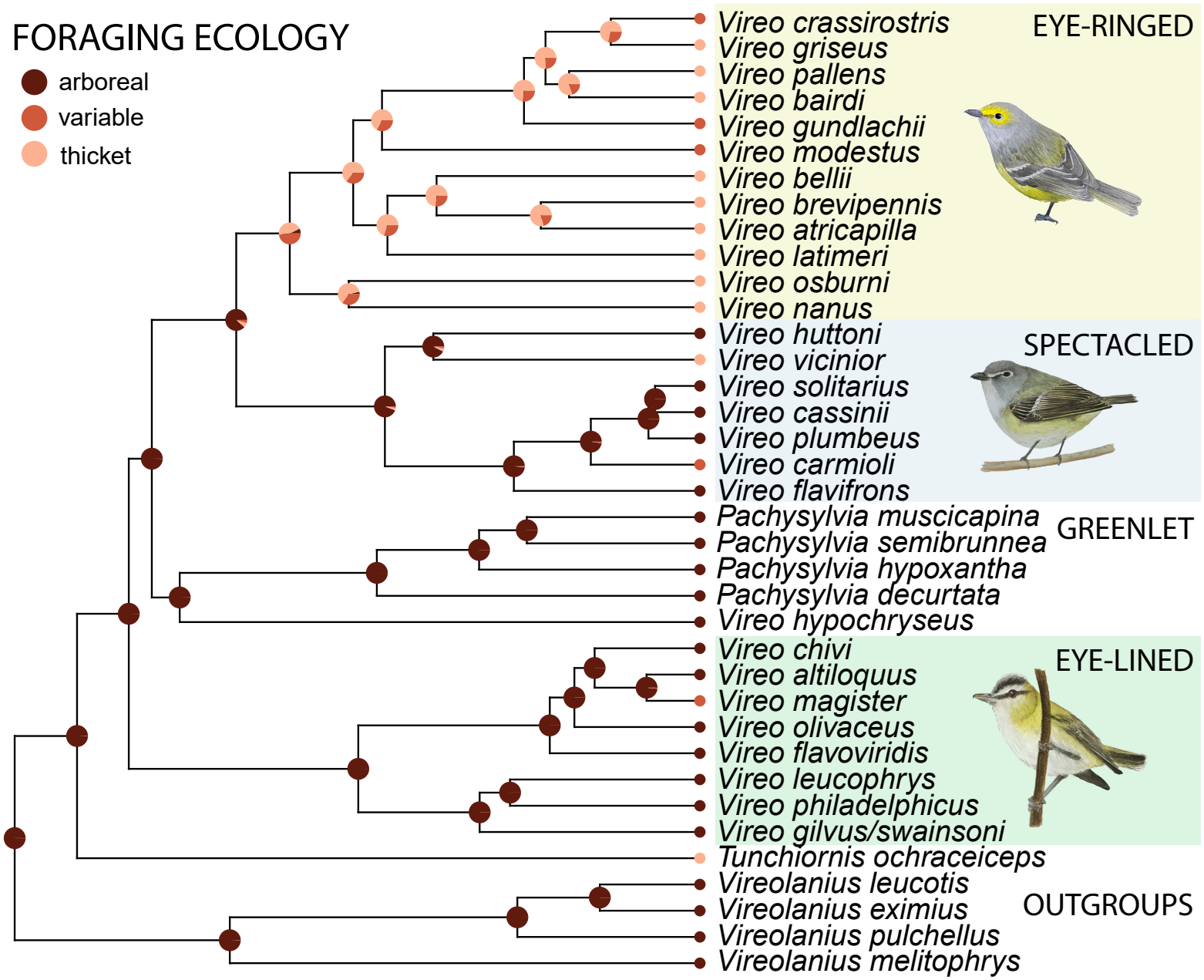
Ancestral state reconstruction of foraging ecology using an averaged model (ER, SYM, ARD). Marginal states are shown on internal nodes. Shaded boxes are color-coded by clade: eye-ringed (yellow), spectacled (blue), and eye-lined (green). Original illustrations by Linnea Schaefer.

Finally, the ARD model provided the strongest support for reconstruction of migratory behavior (ER = 0.035, SYM = 0.215, ARD = 0.750). The ancestor of *Vireo-Pachysylvia* was likely non-migratory, although there have been multiple independent transitions to migratory behavior as well as losses of that behavior which makes it difficult to recover the state at the ancestral node; both the eye-lined and spectacled vireos are largely migratory, while eye-ringed vireos, greenlets, and vireonids that are outgroups to *Vireo* plus *Pachysylvia* (e.g, *Vireolanius*) are mostly non-migratory (Supplemental Fig. S6).

## DISCUSSION

The primary objective of our study was to examine the evolution of phenotypic, ecological, and behavioral traits in the *Vireo-Pachysylvia* lineage in a phylogenetic context, and to test predictions about conservatism versus lability in different traits. Specifically, we hypothesized that plumage, foraging ecology, and certain features of song (e.g., frequency, length) would show phylogenetic conservatism (Hamilton, 1958, 1962; Orenstein & Barlow, 1981; Mejias *et al*., 2020) whereas habitat preference and migratory behavior would show lability (Cicero & Johnson, 1998). Our phylogenetically-controlled results largely match these predictions, although habitat preference also shows strong phylogenetic signal. In addition, song characteristics related to complexity (total number of notes and number of unique notes) likewise show conservatism, contrary to what we hypothesized. While our results support the findings of Mejias *et al*. (2020) that phylogeny and morphology are closely associated with song variation in *Vireo-Pachysylvia*, latitude and island endemism also emerged as important as drivers in our analyses.

### Corroboration and resolution of phylogenetic relationships

Hamilton (1958, 1962) used phenotypic and ecological traits (especially foraging ecology) to infer species relationships within *Vireo*, and our molecular phylogeny verified his broad taxonomic hypotheses. We included multiple representatives across all genera of Vireonidae plus outgroups and were able to expand the phylogeny of Slager *et al*. (2014) by including the Cuban Vireo (*V. gundlachii*) and the Cayman Island subspecies of Yucatan Vireo (*V. magister caymanensis*). We were unable to analyze five species (*V. caribaeus*, *V. gracilirostris, V. masteri*, *V. nelsoni*, *V. sclateri*) due to a lack of available genetic samples. In agreement with Slager *et al*. (2014), core Vireonidae (*Cyclarhis, Hylophilus*, *Pachysylvia, Tunchiornis*, *Vireo,* and *Vireolanius*) form a strongly supported monophyletic clade, with species of *Pachysylvia* nested within *Vireo*. Other corroborating results include: a sister relationship between *Tunchiornis* (formerly *Hylophilus*) *ochraceiceps* and *Vireo* plus *Pachysylvia*; a split of *Vireo* into eye-lined, eye-ringed, and spectacled clades; an additional subdivision of eye-lined forms into two subclades (“*Vireo gilvus*” and “*Vireo olivaceus*”); and the placement of two eye-ringed vireos (*V. huttoni*, *V. vicinior*) as sister to spectacled vireos rather than other eye-ringed species. We also found a sister relationship between *Pachysylvia* and *V. hypochryseus* in the eye-ringed/spectacled clade but with low support; this relationship was unresolved in Slager *et al*. (2014). Additional work is needed to resolve deeper phylogenetic relationships within the Vireonidae. Such work may entail increased sampling of taxa and loci (possibly including genome-scale data) as well as approaches that account for different evolutionary histories between loci.

We also corroborated evidence of cryptic diversity within eye-lined vireos, with several species in the “*V. olivaceus*” clade appearing non-monophyletic. Slager *et al*. (2014) showed in their ND2 gene tree that *V. flavoviridis* from eastern Mexico (Campeche) is sister to *V. olivaceus* whereas samples of *V. flavoviridis* from western Mexico (Michoacán) and Central America (Guatemala, Honduras, Panama) are sister to the entire clade containing *V. magister*, *V. olivaceus*, *V. altiloquus*, and *V. chivi* (labeled in their tree as *V. olivaceus* from South America); basal support was generally low, however. Our multi-locus phylogeny likewise showed polyphyly in *V. flavoviridis* but with higher support, with samples from southern Mexico (Chiapas), Costa Rica, and Louisiana falling out as sister to *V. olivaceus* while samples from western Mexico (Nayarit), New Mexico, and Ecuador were sister to the entire clade. The samples from Louisiana, New Mexico, and Ecuador are outside of the known breeding range of *V. flavoviridis* (Brewer *et al*., 2024), with the Louisiana and New Mexico samples representing vagrant individuals. In contrast, Battey & Klicka (2017) found using RADseq data that all samples of *V. flavoviridis* clustered together apart from other species in the clade, although they also found some evidence of a split between the two groups and concluded that they are in an early stage of speciation. Also of interest is *V. magister*, with the nominate subspecies (*V. m. magister*) distributed primarily in southeastern Mexico (Yucatan Peninsula), Belize, and Honduras (including offshore islands), and a geographically disjunct subspecies (*V. m. caymanensis*) restricted to Grand Cayman Island. Genetic work by Slager *et al*. (2014) and Battey & Klicka (2017) included only samples from Mexico, and thus our study is the first to provide molecular data on *V. m. caymanensis.* These results show *V. m. caymanensis* to be sister to *V. altiloquus,* while *V. m. magister* is sister to *V. olivaceus* plus the eastern group of *V. flavoviridis.* The Grand Cayman population of *V. magister* was originally described as a new species (Cory, 1887), and Bradley (1994) reported on the suggestion that it should be considered specifically distinct based on differences in song, size, and iris color. Although the Grand Cayman population of *V. magister* has been retained as a subspecies (Johnston *et al.,* 1971; Brewer, 2020a), our results support species-level treatment. Finally, *V. altiloquus* from the Bahamas is sister to *V. chivi* whereas all other samples of *V. altiloquus* fall out (along with *V. magister* from the Cayman Islands) in a separate Caribbean clade. However, that node is not well-supported and further data are needed to clarify those relationships. Ultimately, disentangling the evolutionary history of the *V. olivaceus* clade will require additional sampling and sequencing effort, as well as subspecies-level song and trait assessment. Broadly, our data support previous findings of polyphyly and are further evidence for the cryptic diversity present within Vireonidae.

### Phylogenetic signal versus lability in phenotypic, ecological, and behavioral traits

Using our multi-locus phylogeny which shows strong support for major clades within *Vireo-Pachysylvia*, we provide the first tests of phylogenetic signal in diverse traits in addition to song (Mejias *et al.,* 2020). Moreover, we use ancestral state reconstructions to assess how these traits have changed through the evolutionary history of the group. While our data suggest correlated trait evolution (e.g., as in Darwin’s finches; Podos, 2001), future work would benefit from rigorously testing whether the different traits have evolved together as well as from genome-scale data to understand the genetic architecture underlying trait evolution in this system.

In accordance with our predictions, we found that eye pattern (ringed versus lined) and wing bars (presence or absence) are phylogenetically conserved within clades. Furthermore, phylogenetic conservatism is evident in morphological traits including bill and body size. Our results suggest that the common ancestor of *Vireo* and *Pachysylvia* was eye-lined and lacked wing bars, and that the transition to an eye-ringed (including spectacled) phenotype corresponds to an early divergence within this group. Subsequently, a single transition led to the divergence of spectacled species within the eye-ringed clade. Eye-ringed and spectacled species of *Vireo* also gained wing bars, a trait that was lost later in a few species (*V. brevipennis, V. latimeri,* and *V. osburni*). Studies in other songbirds have shown that plumage ornaments such as wing bars are sexually selected traits that may be used for status signaling and mate choice or aggressive interactions (e.g., Török *et al*. 2003; Senar *et al*., 2004; Bókony *et al*., 2006; Fialko & Price, 2025). While certain eye and wing patterns may be advantageous in different light environments or used in social contexts such as interspecific aggression to facilitate ecological segregation (Endler, 1993; Fialko & Price, 2025), their functional significance in vireos requires further study.

Although we predicted conservatism in foraging ecology but lability in habitat preference, we found phylogenetic signal in both traits across the *Vireo-Pachysylvia* clade. Thicket foraging occurs almost exclusively in eye-ringed vireos whereas most other species prefer arboreal foraging. Not surprisingly, arboreal foragers also prefer more closed habitats. Furthermore, it is interesting to note that species within particular clades share more specific foraging traits such as gleaning behavior and substrate. For example, spectacled vireos (*V. flavifrons, V. solitarius, V. plumbeus, V. cassinii*) forage frequently on bark and seem to be more tolerant of conifers (Winkler *et al*., 2020), in contrast to the dominant foraging tactic of foliage-gleaning or sally-gleaning in other vireos where obtaining insects from a three-dimensional foliage (i.e., needle) cluster would be challenging. Thicket foragers, on the other hand, show more variability in their habitat preference: of the 12 thicket-foraging species in the eye-ringed clade, three prefer closed habitats, four prefer open habitats, and five were classified as generalists. Ecological shifts into different habitats have been invoked previously as drivers of diversification in vireos (e.g., Cicero & Johnson, 1998; Carpenter *et al.,* 2022b) and other morphologically constrained groups of birds (e.g., *Empidonax* flycatchers; Johnson & Cicero, 2002). Furthermore, a study of jaw musculature in Vireonidae in the context of thicket versus arboreal foraging suggests that adaptive shifts occurred due to competition for food resources (Hamilton, 1962; Orenstein & Barlow, 1981). Such partitioning may enable sympatry and/or syntopy among species (e.g., Johnston, 1975), including where resident and migratory species overlap on wintering grounds (Greenberg *et al*., 1993).

In contrast to the phylogenetic conservatism of habitat and foraging traits, we found no phylogenetic signal or clear ancestral shift in migratory strategy. The multiple gains and losses in migratory behavior support our prediction that this is a labile trait in vireos, a result similar to that recovered for other avian groups (Outlaw *et al*., 2003; Voelker *et al*., 2013; Gómez-Bahamón *et al*., 2020). Interestingly, we found multiple instances where changes in migratory strategy correspond to splits between sister taxa (e.g., migratory *V. griseus* and non-migratory *V. crassirostris;* migratory *V. atricapilla* and non-migratory *V. brevipennis*; partially migratory *V. altiloquus* and non-migratory *V. magister;* migratory *V. philadelphicus* and non-migratory *V. leucophrys*). Switches in migratory behavior have been shown to be important in avian speciation (Uy *et al*., 2018; Gómez-Bahamón *et al*., 2020).

### Song evolution in Vireo-Pachysylvia

Song may act as a key driver of species divergence due to its importance in resource defense and mate choice (Mason *et al*., 2017). Because ancestral song constraints can shape patterns of song evolution and drive avian diversification, either independently or through trade-offs with visual signals such as plumage (Ryan & Brenowitz, 1985; Irwin, 1988; Päckert *et al*., 2009, Tobias *et al*., 2010; Wilkins *et al*., 2013; Mason *et al*., 2014), phylogeny must be accounted for when testing hypotheses on drivers of song divergence.

Song variation across the *Vireo*-*Pachysylvia* lineage is strongly associated with phylogeny in support of the phylogenetic constraints hypothesis (Rheindt *et al*., 2004; Arato & Fitch, 2021; Rivera *et al*., 2023). This hypothesis predicts that acoustic traits of closely related species should be more similar to one another compared to distantly related species (McCracken & Sheldon, 1997; Laiolo & Rolando, 2003; Päckert *et al.,* 2007; Cicero *et al*., 2020). Of the 11 song variables that we measured, all were significantly different from zero by Blomberg’s K while six were also significant by Pagel’s λ. The highest values (i.e., strongest phylogenetic signal) in both indices were in song length, frequency range, and total number of notes. Pagel’s λ also showed strong signal in high frequency and in the number of unique notes. Mejías *et al*. (2020) likewise reported strong phylogenetic signal in song across the Vireonidae, with song length exhibiting the strongest signal. Similar findings have been reported for other avian lineages such as *Aimophila* and *Peucaea* sparrows, which show stronger phylogenetic signal for song structure and vocal duet behavior compared to morphological traits (Cicero *et al*., 2020).

Importantly, a study of *V. griseus* in Bermuda (Mejías *et al*., 2021) found that phylogenetic distance was important in driving responses to song playbacks, i.e., individuals had weaker responses to songs of more distantly related vireonid species, suggesting that phylogenetically conserved song traits function to reinforce reproductive isolation in the family. Thus, although vireonid songs are distinctly species-specific and can vary due to learning, they still strongly reflect phylogenetic history. In support of this result, a global phylogenetically-controlled analysis of song patterns in vocal learning birds (including 952 vireonids) and non-learners found that mechanisms of vocal production (e.g., syringeal morphology, a phylogenetically conserved trait [Ames, 1971]) were more important than learning ability in affecting acoustic patterns (James *et al*., 2026).

When controlling for phylogeny, morphology PC1 emerged as the most significant variable associated with song PC1 (largely a frequency axis) in all of our phylogenetic generalized linear mixed models. Morphology PC1 largely reflects bill dimensions while controlling for body size. Specifically, we found an inverse relationship between bill size and song frequency in vireos whereby species with smaller bills (higher morphology PC1 score) tend to have higher frequency songs (higher song PC1 score). These findings support the morphological constraints hypothesis on bird song evolution, which posits that songs are constrained by body size as well as bill size and shape (Podos, 2001; Derryberry *et al*., 2018; Demery *et al.,* 2021; Mikula *et al*., 2021; Friis *et al*., 2022). Mejías *et al*. (2020) reported that song evolution at the family level in Vireonidae is partially driven by phylogenetically conserved morphological traits. Specifically, they found that vireonids with shorter, stouter bills and larger bodies sang songs with lower minimum and maximum peak frequency compared with species with longer, thinner bills and smaller bodies. However, they did not control for the dependency of body size and bill characters. Both our study and that of Mejias *et al*. (2020) provide strong evidence that morphology affects song evolution in vireos, but our study highlights the importance of jointly analyzing different morphological traits to understand which ones have the greatest effect (Derryberry *et al*., 2018; Demery *et al*., 2021; Friis *et al*., 2022).

Another hypothesis for the evolution of bird song is that of acoustic adaptation, which proposes that selection will favor sounds that transmit best through the habitat to minimize sound degradation (Morton, 1975; Rothstein & Fleischer, 1987). Species in closed habitats are predicted to have acoustic signals that are longer in duration and have lower frequencies (minimum, mean, maximum, peak), narrower frequency bandwidths, and lower repetition rates (Freitas *et al*., 2024). We did not find any association between song and habitat preference in the *Vireo-Pachysylvia* clade; our model that included habitat preference was the least likely to explain song PC1 when taking into account both phylogeny and morphology. If acoustic adaptation were an important driver, we would expect spectacled and eye-lined species (e.g., *V. solitarius* and *V. olivaceus,* respectively) that coexist in closed habitats and forage arboreally (but in different microhabitats) to converge vocally, but such convergence is not evident from our data. These results are not surprising given that Mejías *et al*. (2020) did not find any relationship between habitat and song across the entire Vireonidae. Furthermore, prior studies have shown mixed support for acoustic adaptation, with some data showing strong effects of habitat (e.g., Slabbekoorn & Smith, 2002; Derryberry, 2009; Karin *et al*., 2018) while broader meta-analyses provide minimal or conflicting evidence (Boncoraglio & Saino, 2007; Ey & Fischer, 2009; Hardt & Benedict, 2021; Mikula *et al*., 2021; Freitas *et al*., 2024; Bacquelé *et al*., 2026). Although our data overall do not support the acoustic adaptation hypothesis, we did find that arboreal foragers have songs with higher minimum frequencies, contrary to expectations of acoustic adaptation. These differences may reflect acoustic consequences of perch height selection, which has been shown to affect song transmission in other avian groups (Nemeth *et al*., 2001; Chitnis *et al*., 2020). Whether habitat partitioning by vireos for foraging (Hamilton, 1958, 1962) influences perch height selection for singing has not been studied and deserves investigation. Ultimately, the optimal song properties for a species are determined by a complex interplay of habitat-specific signal transmission, ambient noise, physical and phylogenetic constraints of singers, and social interactions (Brumm & Naguib, 2009; Bacquelé *et al*., 2026).

We also detected an inverse relationship between breeding range latitude and song frequency, but only in models that also accounted for morphology and island endemism. Numerous studies have shown that song is influenced by sexual selection and other factors across latitudinal gradients (Mountjoy & Leger, 2001; Collins *et al*., 2009; Weir & Wheatcroft, 2011; Singh & Price, 2015). Those studies have largely focused on song complexity which variably incorporates measures of repertoire size, acoustic frequency, timing, and structure (Najar & Benedict, 2018). Wei *et al*. (2017), for example, found that non-migratory species of Cettiidae bush warblers have longer songs at higher latitudes, reflecting an increased importance of sexual selection by female choice. Likewise, Weir *et al*. (2012) attributed more rapid divergence of bird songs at higher latitudes to increased sexual selection along with occupation of more diverse habitats and fewer competing species compared with tropical regions. Despite these findings, latitude is confounded with migration and only 16 of 29 studies (55%) reviewed by Najar & Benedict (2018) showed a relationship between song complexity and those two variables. Furthermore, Mountjoy & Leger (2001) found a strong positive relationship between migratory distance and repertoire size in *Vireo* but rejected various hypotheses to explain this relationship, and concluded that sexually selected traits result from life history correlates of migration rather than migration distance per se. Given that songs vary geographically within at least some wide-ranging vireo species (e.g., *V. gilvus*: Lovell *et al*., 2021; Carpenter *et al*., 2022a; *V. griseus*: Borror, 1987; *V. huttoni*: Baril, 1998; *V. olivaceus*: Borror, 1981), more studies are needed to examine the influence of selection on song across latitudes in vireonids. In our study, the fact that latitude emerged as significant only when island endemism was included in the model underscores the importance of accounting for multiple species traits when investigating the drivers of song variation.

Despite overall phylogenetic constraints on song, it is possible that *Vireo* species differ in song learning and that such differences explain variation in repertoire size as well as cultural convergence or mimicry (Woolley & Sakata, 2019). While some species such as *V. huttoni* have only one song in their repertoire, others such as *V. olivaceus* have much larger repertoires (Borror, 1972; Acheson, 2020). Habitat does not appear to be a strong predictor of repertoire size, as species in closed habitats have both small (e.g., *V. huttoni*) and large (e.g., *V. olivaceus*, *V. philadelphicus*) repertoires. Interestingly, at least two species with larger repertoires are known to mimic the songs of other species (*V. philadelphicus,* Rice, 1978; *V. griseus,* Hopp, 2022). To understand the evolution of this behavior, it is important to evaluate processes that drive song variation in a social as well as phylogenetic context. For example, our data show that *V. philadelphicus* is most closely related to members of the *V. gilvus* complex (*V. leucophrys, V. gilvus, V. swainsoni*), yet *V. philadelphicus* differs from members of this complex in various song traits such as song length, total number of notes, and number of unique notes (Fig. 4). Rather, the songs of *V. philadelphicus* are similar to those of *V. olivaceus*, a species in a different subclade of eye-lined vireos with which it has co-occurs (Rice, 1978; Robinson, 1981). Rice (1978) hypothesized that song similarities between these two species is the result of character convergence or social mimicry, whereby the smaller *V. philadelphicus* mimics the song of *V. olivaceus* to advertise territorial occupancy to *V. olivaceus* (which does not discriminate the song) and thus avoids engaging in “potentially maladaptive physical encounters.” Although inclusion of repertoire size or social aspects of song was beyond the scope of our study, it would be interesting to study factors that drive these differences across vireos.

### *Vireo* evolution on islands

The genus *Vireo* is known for divergence on Caribbean islands, with island endemic taxa recognized at both the subspecies and species level. Slager *et al*. (2014) included five island endemic species (*V. modestus, V. nanus, V. latimeri, V. bairdi, V. osburni*) in their ND2 analysis but not in their analysis of Z-linked nuclear loci. Their gene tree showed that these species are part of the well-supported eye-ringed clade, but relationships within the clade were poorly resolved. We were able to resolve all of those relationships with strong support. In addition, we found that *V. gundlachii* from Cuba is part of the eye-ringed clade, but it is not closely related to *V. griseus* as previously proposed (Hamilton, 1962; Brewer, 2025). Our phylogenetic data show that island endemic species of *Vireo* are not close relatives, suggesting separate colonizations of islands with subsequent divergence into endemic forms. A comparison of island endemic versus non-endemic vireos found that island endemics have less genetic variation, potentially increasing risk of extinction (Zwartjes, 1999, 2003). Furthermore, a study of inter-island genetic and cultural (song) variation in *V. crassirostris* found greater divergence in both sets of traits on islands that are more isolated and geographically distant from the mainland (Walker, 1998). While historical biogeography was beyond the scope of our study, our data provide a useful framework for developing a time-calibrated phylogeny and reconstructing the history of colonization and diversification events in island endemic vireos.

Assessment of trait evolution in the island endemics revealed that those species are characterized by longer tarsi (higher values on morphology PC2), lower frequency songs (lower values on song PC1), and reduced song complexity. Specifically, four of the six island endemics in our study (*V. bairdi, V. modestus, V. nanus*, and *V. osburni*) have evolved songs with increased repetitive elements. *Vireo osburni* (Jamaica) shows the most extreme divergence with a highly repetitive song comprised of a single note type. Bird song evolution on islands has long intrigued ornithologists (Baker *et al*., 2006; Morinay *et al*., 2013), especially in the context of other factors including latitude and interspecific competition (Robert *et al.,* 2021a, 2021b), morphological adaptation (Podos & Nowicki, 2004), phenotypic traits (Aleixandre *et al.,* 2013; Reudink *et al*., 2021), and processes associated with insularity (e.g., founder effects, reduced sexual selection; Robert *et al*., 2021a). The presence of other sympatric species also can affect song elements related to complexity and performance on islands (Morinay *et al.,* 2013). We found evidence of such divergence within a single island: *V. modestus* and *V. osburni* are both endemic to Jamaica but *V. modestus* songs have many fewer notes (average = 8 versus 30, respectively) and more note variability. *Vireo modestus* also has a larger vocal repertoire than *V. osburni*, is more common and widespread across the island, and has a more generalized habitat preference (Brewer, 2020b; Murray & Slager, 2020). We only analyzed songs for the nominate subspecies of each species for which we had genetic data, but different vireo subspecies are also restricted to specific islands in the Caribbean (e.g., *V. crassirostris*, *V. altiloquus*). Given the diversity among assemblages of vireo species on different Caribbean islands, this represents an excellent system for additional study to untangle the drivers of song complexity and divergence in island endemic songbirds.

## CONCLUSIONS

This study provides an assessment of phylogenetic relationships in Vireonidae with a focus on examining trait evolution in the phenotypically, ecologically, and behaviorally diverse *Vireo-Pachysylvia* lineage. In addition, it provides novel song data across the lineage and explores the association between song and phylogeny, morphology, ecology, behavior, and geography. Finally, it assesses patterns associated with island endemism. Our multilocus molecular dataset generally corroborates prior work but resolves specific relationships and provides new data on two island endemic taxa (*V. magister caymanensis, V. gundlachii*). Overall, phenotypic, ecological, and behavioral traits show strong phylogenetic conservatism. These traits include eye pattern, wing bars, bill morphology, body size, foraging ecology, habitat preference, and song characteristics. Migratory behavior, in contrast, is the most labile trait and likely contributed to diversification within vireos. Song differences are associated primarily with phylogeny, morphology, centroid latitude of the breeding range, and island endemism. Furthermore, island endemic species included in our study show morphological changes and reduced song complexity compared to species with broader distributions. This study shows that variation in key traits has enabled diversification and sympatry within the *Vireo-Pachysylvia* clade, contributes to a growing literature on trait evolution in birds, and provides a framework for future studies focused on the genomic basis and significance of avian functional traits.

## Acknowledgements

This study was the product of an undergraduate honors thesis by Linnea Schaefer at the University of California, Berkeley. We would like to thank the following institutions and their staff for providing songs and tissue samples: Songs–Macaulay Library, Museum of Vertebrate Zoology, Xeno-canto; Tissues–American Museum of Natural History, Field Museum of Natural History, Louisiana State University Museum of Natural Science, Museum of Vertebrate Zoology, National Museum of Natural History, Royal Ontario Museum, The Academy of Natural Sciences of Drexel University, Universidad Nacional Autónoma de México, University of Florida Museum of Natural History, University of Kansas Biodiversity Institute & Natural History Museum, University of New Mexico Museum of Southwestern Biology, and University of Washington Burke Museum of Natural History and Culture. We also thank Lydia Smith, Cynthia Wang-Claypool, and the following UC Berkeley undergraduates for their assistance in the Evolutionary Genetics Laboratory of the Museum of Vertebrate Zoology: Yuchen Cao, Helen Choi, Evan Corral, Elyse Freitas, Anna Hiller, Sakina Palida, Joshua Peñalba, and Amelia Chin-Young Tsai. Ammon Corl and Nathanael Herrera advised on statistical methods. Diego Ocampo translated the abstract into Spanish. We received five anonymous reviews on earlier versions of this manuscript that provided helpful comments. Original illustrations of *V. olivaceus*, *V. cassinii*, and *V. griseus* were created by Linnea Schaefer for this publication and are used with permission.

## Data Availability

The R code used in data analyses are deposited in GitHub (https://github.com/linnea-schaefer/Vireo), and DNA sequences are deposited in GenBank.

## Supporting Information

Supplemental Table S1. Specimens sequenced for this study, with associated GenBank accession numbers.

Supplemental Table S2. Breeding distribution and trait data (phenotype, ecology, behavior, geography, and song) used in phylogenetic analyses of *Vireo* and *Pachysylvia*. Six species are restricted to a single island, as indicated by their breeding distribution. *Vireo gilvus* and *V. swainsoni* are treated together because the data were compiled before the species *V. gilvus* was split. Missing song data are indicated by dashes. See Supplemental Table S3 for song metadata.

Supplemental Table S3. Recordings, number of songs measured, and associated metadata used in analyses of *Vireo* and *Pachysylvia*. Song measurements of *Vireo* species not included in phylogenetic analyses (*V. caribaeus, V. gracilirostris, V. masteri, V. nelsoni, V. sclateri*) are available upon request. See Supplemental Table S2 for song measurement data.

Supplemental Figure S1. Full Bayesian tree with all samples (n = 184) included in this study.

Supplemental Figure S2. Full Maximum Likelihood tree with all samples (n = 184) included in this study.

Supplemental Figure S3. Box plots showing principal component scores (PC1, PC2) for both song and morphology versus island endemism. Song PC1 and minimum frequency are also plotted against foraging ecology for endemic versus non-endemic species. Significance values were generated with a phylogenetic ANOVA.

Supplemental Figure S4. Relationship between the total number of notes and the number of unique note types per song. The maximum ratio of note types is one (i.e., every note in the song is unique). Species in light blue have songs with fewer unique notes relative to the total number of notes in the song (ratio less than or equal to 0.5, indicating a more repetitive song structure). *Vireo osburni* is an outlier in having the most repetitive song type. Triangles distinguish island endemic species. Box inset magnifies closely clustered species (lower left of plot).

Supplemental Figure S5. Ancestral state reconstruction of habitat preference using a SYM model. Marginal states are shown on internal nodes. Shaded boxes are color-coded by clade: eye-ringed (yellow), spectacled (blue), and eye-lined (green). Original illustrations by Linnea Schaefer.

Supplemental Figure S6. Ancestral state reconstruction of migratory behavior using an ARD model. Marginal states are shown on internal nodes. Shaded boxes are color-coded by clade: eye-ringed (yellow), spectacled (blue), and eye-lined (green). Original illustrations by Linnea Schaefer.

## Supplemental Figures

Figure S1. Full Bayesian tree with all samples (n = 184) included in this study.

Figure S2. Full Maximum Likelihood tree with all samples (n = 184) included in this study.

Figure S3. Box plots showing principal component scores (PC1, PC2) for both song and morphology versus island endemism. Song PC1 and minimum frequency are also plotted against foraging ecology for endemic versus non-endemic species. Significance values were generated with a phylogenetic ANOVA.

Figure S4. Relationship between the total number of notes and the number of unique note types per song. The maximum ratio of note types is one (i.e., every note in the song is unique). Species in light blue have songs with fewer unique notes relative to the total number of notes in the song (ratio less than or equal to 0.5, indicating a more repetitive song structure). *Vireo osburni* is an outlier in having the most repetitive song type. Triangles distinguish island endemic species. Box inset magnifies closely clustered species (lower left of plot).

Figure S5. Ancestral state reconstruction of habitat preference using a SYM model. Marginal states are shown on internal nodes. Shaded boxes are color-coded by clade: eye-ringed (yellow), spectacled (blue), and eye-lined (green). Original illustrations by Linnea Schaefer.

Figure S6. Ancestral state reconstruction of migratory behavior using an ARD model. Marginal states are shown on internal nodes. Shaded boxes are color-coded by clade: eye-ringed (yellow), spectacled (blue), and eye-lined (green). Original illustrations by Linnea Schaefer.

