## Supplemental Table 3 for "Evolutionary history is tightly correlated with phenotypic, ecological, and behavioral traits in *Vireo* and *Pachysylvia* (Aves: Vireonidae)"

Table S3. Summary of traits and analyses used in this study, including whether traits were treated as continuous, multi-state discrete, or binary discrete. Morphological traits (bill, tarsus, and mass measurements) were means for the species. Traits were analyzed using the following methods: A – phylogenetic signal; B - phylogenetic principal component analysis (PCA); C – phylogenetic generalized mixed models; D - ancestral character state estimation. Data sources for traits: 1 – This study. 2 – Hamilton, 1962; 3 – Birds of the World, Winkler *et al*., 2020; 4 – Macaulay Library, Cornell Lab of Ornithology (https://macaulaylibrary.org); 5 – AVONET, Tobias *et al*., 2022. See Methods for more detail. The complete data set is given in Supplemental Table S2.

|  | Trait | Description | Type | | Analysis | | Source |
| --- | --- | --- | --- | --- | --- | --- | --- |
|  | Song | 12 variables – see text | Continuous | A, B | | 1 | |
|  | Song | Song PC1 | Continuous | C | | 1 | |
|  | Eye pattern | Ringed, Spectacled, Lined | Discrete, multi | D | | 2, 3, 4 | |
|  | Eye pattern | Ringed, Lined | Discrete, binary | A | | 2, 3, 4 | |
|  | Wing bars | Present, Absent | Discrete, binary | A, D | | 2, 3, 4 | |
|  | Bill length (culmen) | Mean bill length-culmen to tip (mm) | Continuous | A, B | | 5 | |
|  | Bill length (nares) | Mean bill length-nares to tip (mm) |  | A, B | | 5 | |
|  | Bill width | Mean bill width (mm) | Continuous | A, B | | 5 | |
|  | Bill depth | Mean bill depth (mm) | Continuous | A, B | | 5 | |
|  | Tarsus length | Mean tarsus length (mm) | Continuous | A, B | | 5 | |
|  | Body mass | Mean body mass (grams) | Continuous | A, B | | 5 | |
|  | Morphology | Morphology PC1 | Continuous | C | | 1 | |
|  | Habitat preference | Open, Closed, Generalist | Discrete, multi | C, D | | 3 | |
|  | Habitat preference | Open, Closed | Discrete, binary | A | | 3 | |
|  | Foraging ecology | Arboreal, Thicket, Variable | Discrete, multi | C, D | | 2, 3 | |
|  | Foraging ecology | Arboreal, Not arboreal | Discrete, binary | A | | 2, 3 | |
|  | Migratory behavior | Migratory, Non-migratory, Partial | Discrete. multi | C, D | | 2, 3 | |
|  | Migratory behavior | Migratory, Non-migratory | Discrete, binary | A | | 2, 3 | |
|  | Centroid latitude^a^ | Centroid latitude (degrees) | Continuous | C | | 5 | |
|  | Range size | Range size estimated (km^2^) | Continuous | C | | 5 | |
| ^a^ Minimum and maximum latitude were also recorded from AVONET (Tobias *et al*., 2022) but subsequently dropped due to collinearity with centroid latitude. | | | | | | | |
