## Supplemental Table 5 for "Evolutionary history is tightly correlated with phenotypic, ecological, and behavioral traits in *Vireo* and *Pachysylvia* (Aves: Vireonidae)"

Table S5. Phylogenetically-controlled principal component loadings of song and morphological traits on the first three axes. Song PC1 is driven by frequency while song PC2 reflects song length and complexity. Morphology PC1 is largely a bill dimension axis.

| Trait | PC1 | PC2 | PC3 |
| --- | --- | --- | --- |
| *Song* |  |  |  |
| Song Length (s) | -0.1475655 | 0.8606870 | 0.4380960 |
| PFC Number of Inflection Points | -0.1029929 | 0.8592804 | 0.3722893 |
| PFC Minimum Frequency (Hz) | 0.5682917 | -0.4152859 | 0.6433191 |
| PFC Maximum Frequency (Hz) | 0.6831090 | 0.4477682 | -0.4509273 |
| Peak Frequency (Hz) | 0.9245030 | -0.0109208 | 0.1312725 |
| Low (5%) Frequency (Hz) | 0.8599925 | -0.1453023 | 0.4424654 |
| Center (50%) Frequency (Hz) | 0.9701850 | -0.0617276 | 0.1490816 |
| High (95%) Frequency (Hz) | 0.9212421 | 0.2468136 | -0.2645241 |
| Frequency Range (Hz) | 0.6882364 | 0.3896208 | -0.5742215 |
| Total Number of Notes | -0.2751554 | 0.5881525 | 0.5421518 |
| Number of Unique Note Types | 0.0064630 | 0.8434607 | -0.0685090 |
| % variance explained | 0.4601825 | 0.2705406 | 0.1638901 |
| % variance explained (cumulative) | 0.4601825 | 0.7307231 | 0.8946132 |
| *Morphology* |  |  |  |
| Bill Length – culmen | -0.8871746 | -0.0703812 | 0.4206021 |
| Bill Length - nares | -0.8813037 | -0.1899310 | 0.2991945 |
| Bill Width | -0.8163429 | 0.0176171 | -0.4302558 |
| Bill Depth | -0.9109251 | 0.0801697 | -0.1591855 |
| Tarsus Length | -0.6079927 | 0.7577427 | -0.0489348 |
| Mass | -0.6810477 | -0.5760576 | -0.2814271 |
| % variance explained | 0.6583298 | 0.1504064 | 0.0957993 |
| % variance explained (cumulative) | 0.6583298 | 0.8087362 | 0.9045356 |
