## Supplemental Table 6 for "Evolutionary history is tightly correlated with phenotypic, ecological, and behavioral traits in *Vireo* and *Pachysylvia* (Aves: Vireonidae)"

Table S6. Ancestral state reconstruction models with associated AIC and Akaike weight values for different phenotypic, ecological, and behavioral traits in *Vireo* and *Pachysylvia*. The selected models are highlighted in bold.

| Trait | Model | AIC | | Akaike Weight |
| --- | --- | --- | --- | --- |
| Eye pattern | **ER** | | 52.04439 | **0.96604** |
|  | SYM | | 58.75716 | 0.03368 |
|  | ARD | | 68.31027 | 0.00028 |
| Wing bars | **ER** | | 29.87749 | **0.39352** |
|  | SYM | | 29.87749 | 0.39352 |
|  | ARD | | 31.10548 | 0.21297 |
| Habitat preference | ER | | 66.56248 | 0.19236 |
|  | **SYM** | | 63.84971 | **0.74676** |
|  | ARD | | 68.86320 | 0.06089 |
| Foraging ecology | ER | | 61.37303 | 0.32544 |
|  | SYM | | 61.08326 | 0.37618 |
|  | ARD | | 61.54668 | 0.29838 |
|  | **model averaged** | |  |  |
| Migratory behavior | ER | | 78.24028 | 0.03470 |
|  | SYM | | 74.59166 | 0.21508 |
|  | **ARD** | | 72.09290 | **0.75023** |
