## Supplementary figures and images for "Evolutionary history is tightly correlated with phenotypic, ecological, and behavioral traits in *Vireo* and *Pachysylvia* (Aves: Vireonidae)"

### Supplemental Figure 1

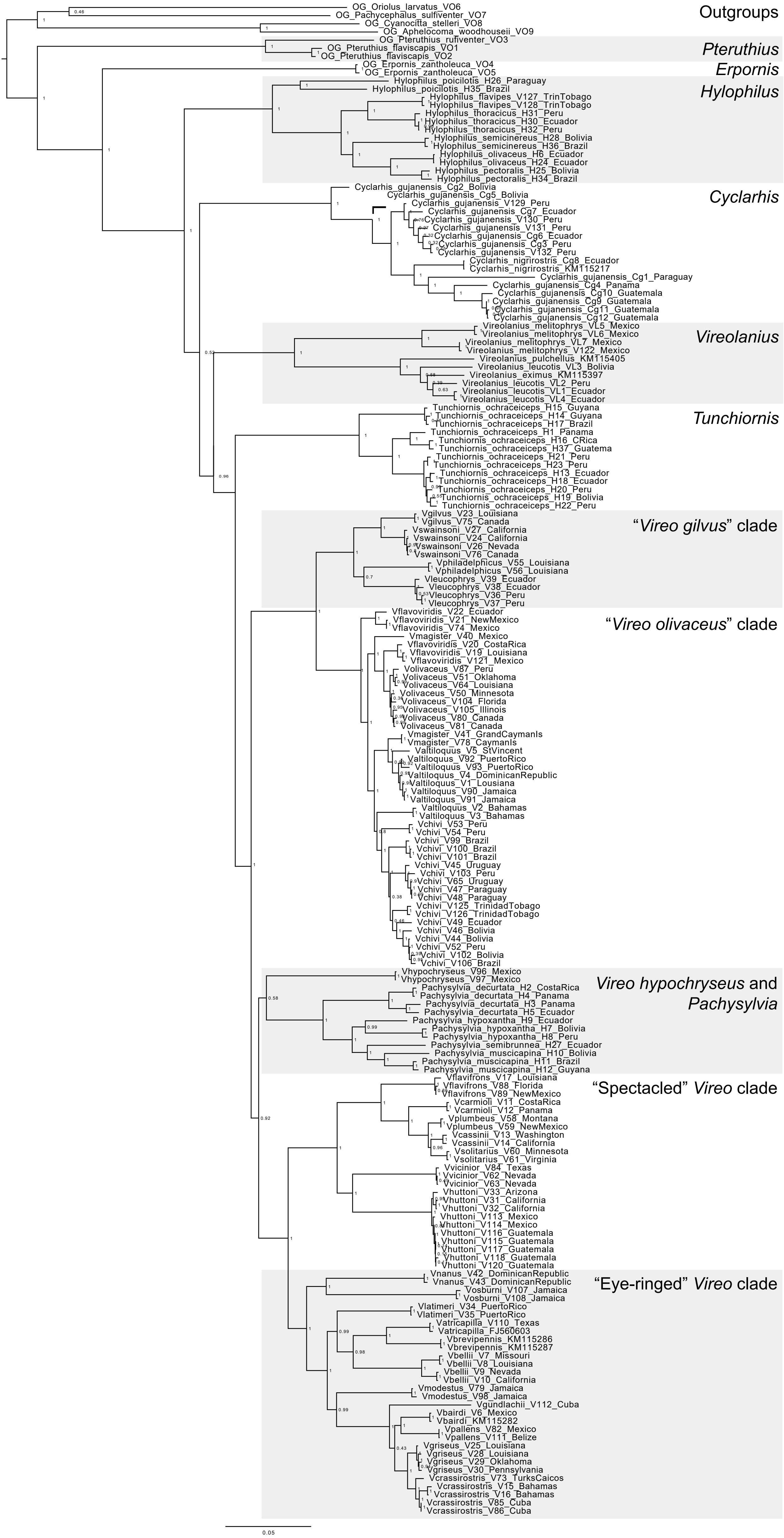

Outgroups
OG_Oriolus_larvatus_VO6
OG_Pachycephalus_sulfiventer_VO7
OG_Cyanocitta_stelleri_VO8
OG_Aphelocoma_woodhouseii_VO9
Pteruthius
OG_Pteruthius_rufiventer_VO3
OG_Pteruthius_flaviscapis_VO1
OG_Pteruthius_flaviscapis_VO2
Erpornis
OG_Erpornis_zantholeuca_VO4
OG_Erpornis_zantholeuca_VO5
Hylophilus
Hylophilus_poicilotis_H26_Paraguay
Hylophilus_poicilotis_H35_Brazil
Hylophilus_flavipes_V127_TrinTobago
Hylophilus_flavipes_V128_TrinTobago
Hylophilus_thoracicus_H31_Peru
Hylophilus_thoracicus_H30_Ecuador
Hylophilus_thoracicus_H32_Peru
Hylophilus_semicinereus_H28_Bolivia
Hylophilus_semicinereus_H36_Brazil
Hylophilus_olivaceus_H6_Ecuador
Hylophilus_olivaceus_H24_Ecuador
Hylophilus_pectoralis_H25_Bolivia
Hylophilus_pectoralis_H34_Brazil
Cyclarhis
Cyclarhis_gujanensis_Cg2_Bolivia
Cyclarhis_gujanensis_Cg5_Bolivia
Cyclarhis_gujanensis_V129_Peru
Cyclarhis_gujanensis_Cg7_Ecuador
Cyclarhis_gujanensis_V130_Peru
Cyclarhis_gujanensis_V131_Peru
Cyclarhis_gujanensis_Cg6_Ecuador
Cyclarhis_gujanensis_Cg3_Peru
Cyclarhis_gujanensis_V132_Peru
Cyclarhis_nigrirostris_Cg8_Ecuador
Cyclarhis_nigrirostris_KM115217
Cyclarhis_gujanensis_Cg1_Paraguay
Cyclarhis_gujanensis_Cg4_Panama
Cyclarhis_gujanensis_Cg10_Guatemala
Cyclarhis_gujanensis_Cg9_Guatemala
Cyclarhis_gujanensis_Cg11_Guatemala
Cyclarhis_gujanensis_Cg12_Guatemala
Vireolanius
Vireolanius_melitophrys_VL5_Mexico
Vireolanius_melitophrys_VL6_Mexico
Vireolanius_melitophrys_VL7_Mexico
Vireolanius_melitophrys_V122_Mexico
Vireolanius_pulchellus_KM115405
Vireolanius_leucotis_VL3_Bolivia
Vireolanius_eximus_KM115397
Vireolanius_leucotis_VL2_Peru
Vireolanius_leucotis_VL1_Ecuador
Vireolanius_leucotis_VL4_Ecuador
Tunchiornis
Tunchiornis_ochraceiceps_H15_Guyana
Tunchiornis_ochraceiceps_H14_Guyana
Tunchiornis_ochraceiceps_H17_Brazil
Tunchiornis_ochraceiceps_H1_Panama
Tunchiornis_ochraceiceps_H16_CRica
Tunchiornis_ochraceiceps_H37_Guatema
Tunchiornis_ochraceiceps_H21_Peru
Tunchiornis_ochraceiceps_H23_Peru
Tunchiornis_ochraceiceps_H13_Ecuador
Tunchiornis_ochraceiceps_H18_Ecuador
Tunchiornis_ochraceiceps_H20_Peru
Tunchiornis_ochraceiceps_H19_Bolivia
Tunchiornis_ochraceiceps_H22_Peru
“Vireo gilvus” clade
Vgilvus_V23_Louisiana
Vgilvus_V75_Canada
Vswainsoni_V27_California
Vswainsoni_V24_California
Vswainsoni_V26_Nevada
Vswainsoni_V76_Canada
Vphiladelphicus_V55_Louisiana
Vphiladelphicus_V56_Louisiana
Vleucophrys_V39_Ecuador
Vleucophrys_V38_Ecuador
Vleucophrys_V36_Peru
Vleucophrys_V37_Peru
“Vireo olivaceus” clade
Vflavoviridis_V22_Ecuador
Vflavoviridis_V21_NewMexico
Vflavoviridis_V74_Mexico
Vmagister_V40_Mexico
Vflavoviridis_V20_CostaRica
Vflavoviridis_V19_Louisiana
Vflavoviridis_V121_Mexico
Volivaceus_V87_Peru
Volivaceus_V51_Oklahoma
Volivaceus_V64_Louisiana
Volivaceus_V50_Minnesota
Volivaceus_V104_Florida
Volivaceus_V105_Illinois
Volivaceus_V80_Canada
Volivaceus_V81_Canada
Vmagister_V41_GrandCaymanIs
Vmagister_V78_CaymanIs
Valtiloquus_V5_StVincent
Valtiloquus_V92_PuertoRico
Valtiloquus_V93_PuertoRico
Valtiloquus_V4_DominicanRepublic
Valtiloquus_V1_Lousiana
Valtiloquus_V90_Jamaica
Valtiloquus_V91_Jamaica
Valtiloquus_V2_Bahamas
Valtiloquus_V3_Bahamas
Vchivi_V53_Peru
Vchivi_V54_Peru
Vchivi_V99_Brazil
Vchivi_V100_Brazil
Vchivi_V101_Brazil
Vchivi_V45_Uruguay
Vchivi_V103_Peru
Vchivi_V65_Uruguay
Vchivi_V47_Paraguay
Vchivi_V48_Paraguay
Vchivi_V125_TrinidadTobago
Vchivi_V126_TrinidadTobago
Vchivi_V49_Ecuador
Vchivi_V46_Bolivia
Vchivi_V44_Bolivia
Vchivi_V52_Peru
Vchivi_V102_Bolivia
Vchivi_V106_Brazil
Vireo hypochryseus and Pachysylvia
Vhypochryseus_V96_Mexico
Vhypochryseus_V97_Mexico
Pachysylvia_decurtata_H2_CostaRica
Pachysylvia_decurtata_H4_Panama
Pachysylvia_decurtata_H3_Panama
Pachysylvia_decurtata_H5_Ecuador
Pachysylvia_hypoxantha_H9_Ecuador
Pachysylvia_hypoxantha_H7_Bolivia
Pachysylvia_hypoxantha_H8_Peru
Pachysylvia_semibrunnea_H27_Ecuador
Pachysylvia_muscicapina_H10_Bolivia
Pachysylvia_muscicapina_H11_Brazil
Pachysylvia_muscicapina_H12_Guyana
“Spectacled” Vireo clade
Vflavifrons_V17_Louisiana
Vflavifrons_V88_Florida
Vflavifrons_V89_NewMexico
Vcarmioli_V11_CostaRica
Vcarmioli_V12_Panama
Vplumbeus_V58_Montana
Vplumbeus_V59_NewMexico
Vcassinii_V13_Washington
Vcassinii_V14_California
Vsolitarius_V60_Minnesota
Vsolitarius_V61_Virginia
Vvicinior_V84_Texas
Vvicinior_V62_Nevada
Vvicinior_V63_Nevada
Vhuttoni_V33_Arizona
Vhuttoni_V31_California
Vhuttoni_V32_California
Vhuttoni_V113_Mexico
Vhuttoni_V114_Mexico
Vhuttoni_V116_Guatemala
Vhuttoni_V115_Guatemala
Vhuttoni_V117_Guatemala
Vhuttoni_V118_Guatemala
Vhuttoni_V120_Guatemala
“Eye-ringed” Vireo clade
Vnanus_V42_DominicanRepublic
Vnanus_V43_DominicanRepublic
Vosburni_V107_Jamaica
Vosburni_V108_Jamaica
Vlatimeri_V34_PuertoRico
Vlatimeri_V35_PuertoRico
Vatricapilla_V110_Texas
Vatricapilla_FJ560603
Vbrevipennis_KM115286
Vbrevipennis_KM115287
Vbellii_V7_Missouri
Vbellii_V8_Louisiana
Vbellii_V9_Nevada
Vbellii_V10_California
Vmodestus_V79_Jamaica
Vmodestus_V98_Jamaica
Vgundlachii_V112_Cuba
Vbairdi_V6_Mexico
Vbairdi_KM115282
Vpallens_V82_Mexico
Vpallens_V111_Belize
Vgriseus_V25_Louisiana
Vgriseus_V28_Louisiana
Vgriseus_V29_Oklahoma
Vgriseus_V30_Pennsylvania
Vcrassirostris_V73_TurksCaicos
Vcrassirostris_V15_Bahamas
Vcrassirostris_V16_Bahamas
Vcrassirostris_V85_Cuba
Vcrassirostris_V86_Cuba
1
0.46
0.52
0.63
0.96
0.7
0.8
0.38
0.46
0.58
0.99
0.92
0.96
0.99
0.98
0.99
0.43
0.05

### Supplemental Figure 2

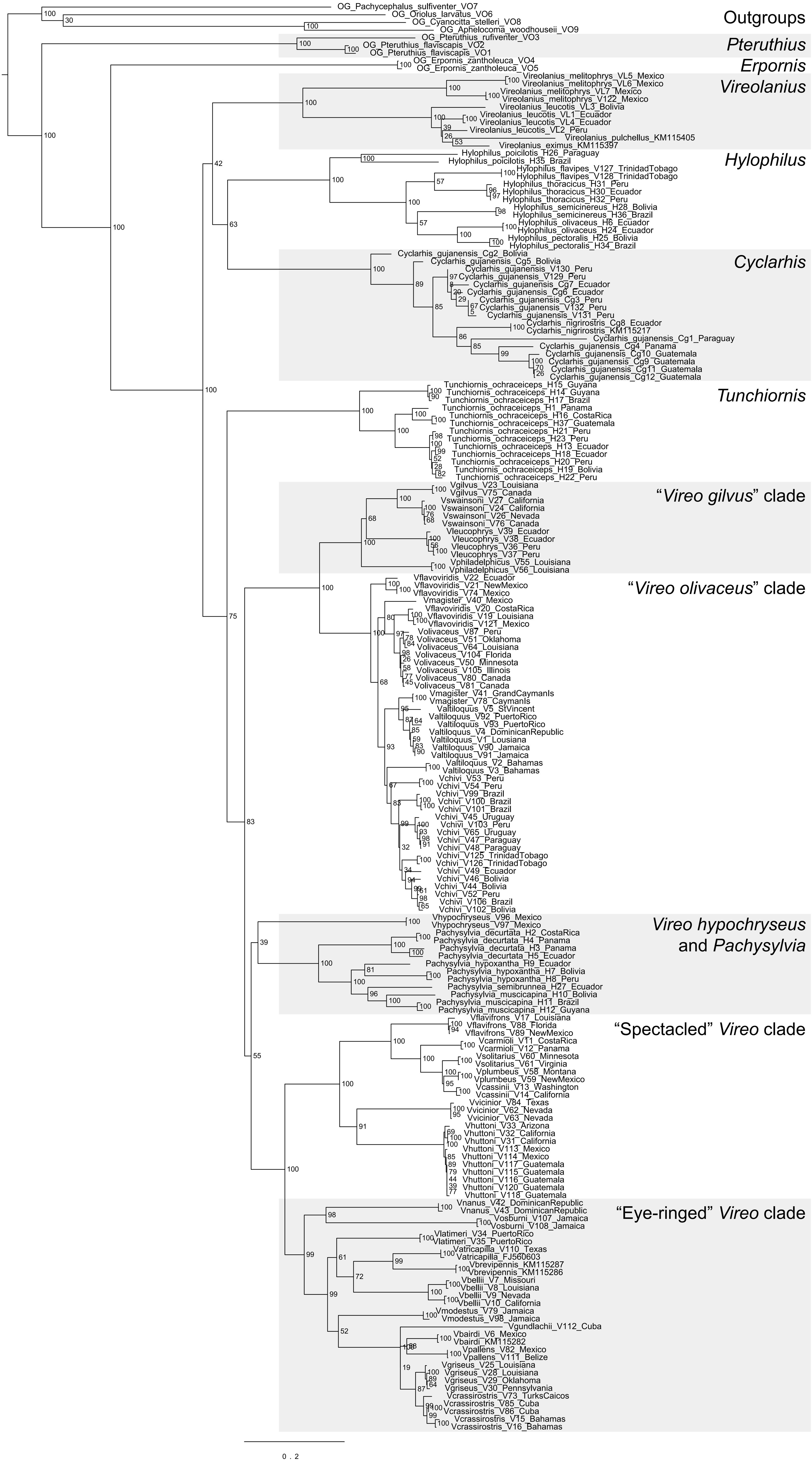

Outgroups
OG_Pachycephalus_sulfiventer_VO7
OG_Oriolus_larvatus_VO6
OG_Cyanocitta_stelleri_VO8
OG_Aphelocoma_woodhouseii_VO9
100 30 100
*Pteruthius*
OG_Pteruthius_rufiventer_VO3
OG_Pteruthius_flaviscapis_VO2
OG_Pteruthius_flaviscapis_VO1
100 100
*Erpornis*
OG_Erpornis_zantholeuca_VO4
OG_Erpornis_zantholeuca_VO5
100
*Vireolanius*
Vireolanius_melitophrys_VL5_Mexico
Vireolanius_melitophrys_VL6_Mexico
Vireolanius_melitophrys_VL7_Mexico
Vireolanius_melitophrys_V122_Mexico
Vireolanius_leucotis_VL3_Bolivia
Vireolanius_leucotis_VL1_Ecuador
Vireolanius_leucotis_VL4_Ecuador
Vireolanius_leucotis_VL2_Peru
Vireolanius_pulchellus_KM115405
Vireolanius_eximus_KM115397
100 100 100 100 100 100 39 26 53
*Hylophilus*
Hylophilus_poicilotis_H26_Paraguay
Hylophilus_poicilotis_H35_Brazil
Hylophilus_flavipes_V127_TrinidadTobago
Hylophilus_flavipes_V128_TrinidadTobago
Hylophilus_thoracicus_H31_Peru
Hylophilus_thoracicus_H30_Ecuador
Hylophilus_thoracicus_H32_Peru
Hylophilus_semicinereus_H28_Bolivia
Hylophilus_semicinereus_H36_Brazil
Hylophilus_olivaceus_H6_Ecuador
Hylophilus_olivaceus_H24_Ecuador
Hylophilus_pectoralis_H25_Bolivia
Hylophilus_pectoralis_H34_Brazil
100 100 100 57 100 96 97 57 98 100 100 100
*Cyclarhis*
Cyclarhis_gujanensis_Cg2_Bolivia
Cyclarhis_gujanensis_Cg5_Bolivia
Cyclarhis_gujanensis_V130_Peru
Cyclarhis_gujanensis_V129_Peru
Cyclarhis_gujanensis_Cg7_Ecuador
Cyclarhis_gujanensis_Cg6_Ecuador
Cyclarhis_gujanensis_Cg3_Peru
Cyclarhis_gujanensis_V132_Peru
Cyclarhis_gujanensis_V131_Peru
Cyclarhis_nigrirostris_Cg8_Ecuador
Cyclarhis_nigrirostris_KM115217
Cyclarhis_gujanensis_Cg1_Paraguay
Cyclarhis_gujanensis_Cg4_Panama
Cyclarhis_gujanensis_Cg10_Guatemala
Cyclarhis_gujanensis_Cg9_Guatemala
Cyclarhis_gujanensis_Cg11_Guatemala
Cyclarhis_gujanensis_Cg12_Guatemala
100 89 85 97 8 20 29 67 5 86 100 85 99 100 70 26
*Tunchiornis*
Tunchiornis_ochraceiceps_H15_Guyana
Tunchiornis_ochraceiceps_H14_Guyana
Tunchiornis_ochraceiceps_H17_Brazil
Tunchiornis_ochraceiceps_H1_Panama
Tunchiornis_ochraceiceps_H16_CostaRica
Tunchiornis_ochraceiceps_H37_Guatemala
Tunchiornis_ochraceiceps_H21_Peru
Tunchiornis_ochraceiceps_H23_Peru
Tunchiornis_ochraceiceps_H13_Ecuador
Tunchiornis_ochraceiceps_H18_Ecuador
Tunchiornis_ochraceiceps_H20_Peru
Tunchiornis_ochraceiceps_H19_Bolivia
Tunchiornis_ochraceiceps_H22_Peru
100 100 90 100 100 100 98 100 99 52 28 82
“*Vireo gilvus*” clade
Vgilvus_V23_Louisiana
Vgilvus_V75_Canada
Vswainsoni_V27_California
Vswainsoni_V24_California
Vswainsoni_V26_Nevada
Vswainsoni_V76_Canada
Vleucophrys_V39_Ecuador
Vleucophrys_V38_Ecuador
Vleucophrys_V36_Peru
Vleucophrys_V37_Peru
Vphiladelphicus_V55_Louisiana
Vphiladelphicus_V56_Louisiana
100 68 100 100 100 76 68 100 56 100 100
“*Vireo olivaceus*” clade
Vflavoviridis_V22_Ecuador
Vflavoviridis_V21_NewMexico
Vflavoviridis_V74_Mexico
Vmagister_V40_Mexico
Vflavoviridis_V20_CostaRica
Vflavoviridis_V19_Louisiana
Vflavoviridis_V121_Mexico
Volivaceus_V87_Peru
Volivaceus_V51_Oklahoma
Volivaceus_V64_Louisiana
Volivaceus_V104_Florida
Volivaceus_V50_Minnesota
Volivaceus_V105_Illinois
Volivaceus_V80_Canada
Volivaceus_V81_Canada
Vmagister_V41_GrandCaymanIs
Vmagister_V78_CaymanIs
Valtiloquus_V5_StVincent
Valtiloquus_V92_PuertoRico
Valtiloquus_V93_PuertoRico
Valtiloquus_V4_DominicanRepublic
Valtiloquus_V1_Lousiana
Valtiloquus_V90_Jamaica
Valtiloquus_V91_Jamaica
Valtiloquus_V2_Bahamas
Valtiloquus_V3_Bahamas
Vchivi_V53_Peru
Vchivi_V54_Peru
Vchivi_V99_Brazil
Vchivi_V100_Brazil
Vchivi_V101_Brazil
Vchivi_V45_Uruguay
Vchivi_V103_Peru
Vchivi_V65_Uruguay
Vchivi_V47_Paraguay
Vchivi_V48_Paraguay
Vchivi_V125_TrinidadTobago
Vchivi_V126_TrinidadTobago
Vchivi_V49_Ecuador
Vchivi_V46_Bolivia
Vchivi_V44_Bolivia
Vchivi_V52_Peru
Vchivi_V106_Brazil
Vchivi_V102_Bolivia
100 100 100 80 100 100 97 78 84 98 26 58 77 45 68
100 95 87 64 85 59 83 90 93
100 67 100 83 100 100 99 100 93 98 91 32 100 34 94 99 61 98 65
*Vireo hypochryseus* and *Pachysylvia*
Vhypochryseus_V96_Mexico
Vhypochryseus_V97_Mexico
Pachysylvia_decurtata_H2_CostaRica
Pachysylvia_decurtata_H4_Panama
Pachysylvia_decurtata_H3_Panama
Pachysylvia_decurtata_H5_Ecuador
Pachysylvia_hypoxantha_H9_Ecuador
Pachysylvia_hypoxantha_H7_Bolivia
Pachysylvia_hypoxantha_H8_Peru
Pachysylvia_semibrunnea_H27_Ecuador
Pachysylvia_muscicapina_H10_Bolivia
Pachysylvia_muscicapina_H11_Brazil
Pachysylvia_muscicapina_H12_Guyana
39 100 100 100 100 100 100 81 100 96 100 100
“Spectacled” *Vireo* clade
Vflavifrons_V17_Louisiana
Vflavifrons_V88_Florida
Vflavifrons_V89_NewMexico
Vcarmioli_V11_CostaRica
Vcarmioli_V12_Panama
Vsolitarius_V60_Minnesota
Vsolitarius_V61_Virginia
Vplumbeus_V58_Montana
Vplumbeus_V59_NewMexico
Vcassinii_V13_Washington
Vcassinii_V14_California
Vvicinior_V84_Texas
Vvicinior_V62_Nevada
Vvicinior_V63_Nevada
Vhuttoni_V33_Arizona
Vhuttoni_V32_California
Vhuttoni_V31_California
Vhuttoni_V113_Mexico
Vhuttoni_V114_Mexico
Vhuttoni_V117_Guatemala
Vhuttoni_V115_Guatemala
Vhuttoni_V116_Guatemala
Vhuttoni_V120_Guatemala
Vhuttoni_V118_Guatemala
100 100 100 94 100 100 100 100 100 95 100
91 100 95 69 100 100 85 89 79 44 39 77
“Eye-ringed” *Vireo* clade
Vnanus_V42_DominicanRepublic
Vnanus_V43_DominicanRepublic
Vosburni_V107_Jamaica
Vosburni_V108_Jamaica
Vlatimeri_V34_PuertoRico
Vlatimeri_V35_PuertoRico
Vatricapilla_V110_Texas
Vatricapilla_FJ560603
Vbrevipennis_KM115287
Vbrevipennis_KM115286
Vbellii_V7_Missouri
Vbellii_V8_Louisiana
Vbellii_V9_Nevada
Vbellii_V10_California
Vmodestus_V79_Jamaica
Vmodestus_V98_Jamaica
Vgundlachii_V112_Cuba
Vbairdi_V6_Mexico
Vbairdi_KM115282
Vpallens_V82_Mexico
Vpallens_V111_Belize
Vgriseus_V25_Louisiana
Vgriseus_V28_Louisiana
Vgriseus_V29_Oklahoma
Vgriseus_V30_Pennsylvania
Vcrassirostris_V73_TurksCaicos
Vcrassirostris_V85_Cuba
Vcrassirostris_V86_Cuba
Vcrassirostris_V15_Bahamas
Vcrassirostris_V16_Bahamas
99 98 100 100 99 61 100 72 99 100 100 100 100 100
52 100 100 58 100 100 19 87 100 89 64 99 100 99 100
100 100 100 42 63 75 83 100 55 100
0.2

### Supplemental Figure 3

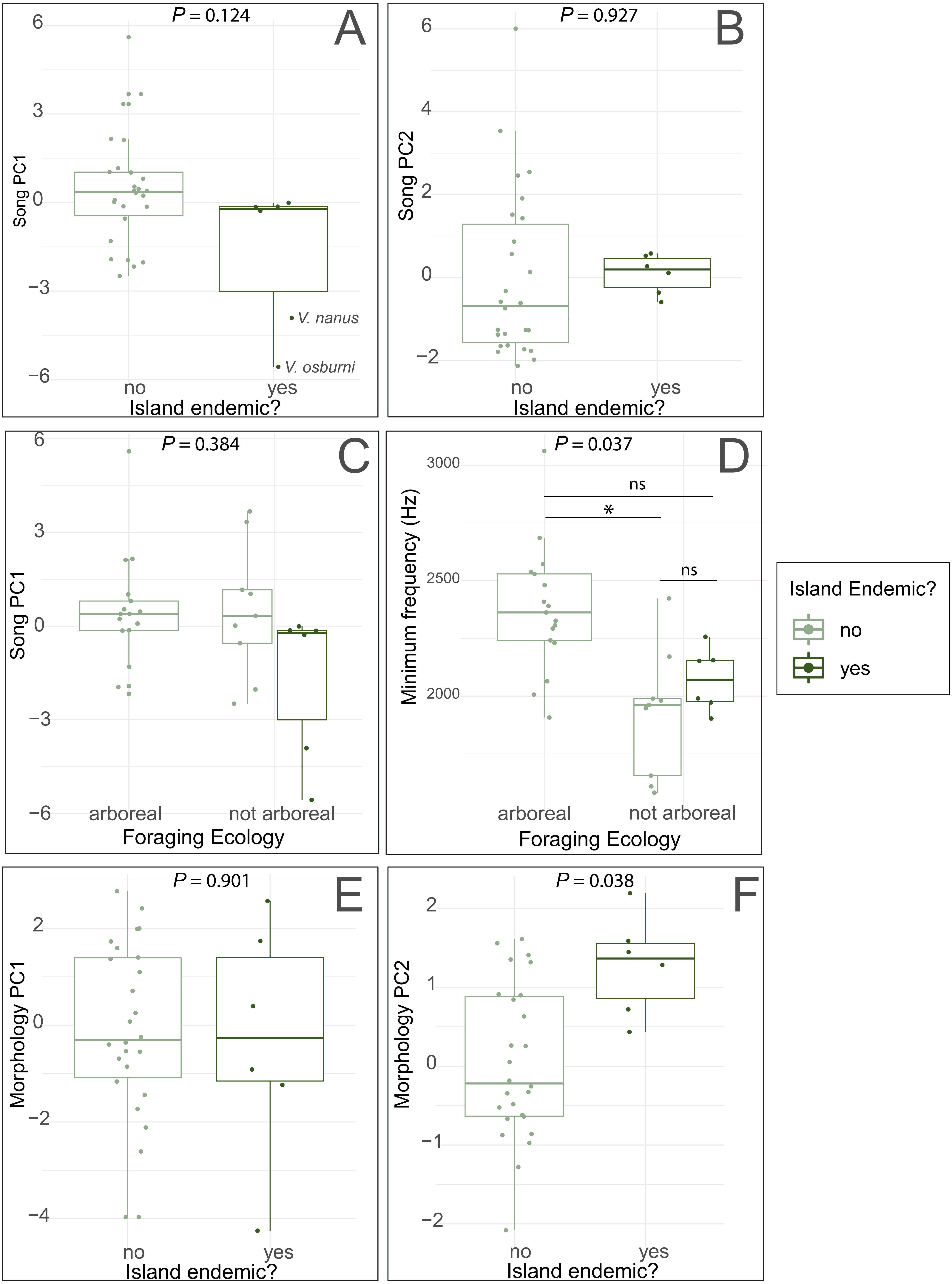

A
P = 0.124
Song PC1
6
3
0
−3
−6
V. nanus
V. osburni
no
yes
Island endemic?
B
P = 0.927
Song PC2
6
4
2
0
−2
no
yes
Island endemic?
C
P = 0.384
Song PC1
6
3
0
−3
−6
arboreal
not arboreal
Foraging Ecology
D
P = 0.037
Minimum frequency (Hz)
3000
2500
2000
ns
*
ns
arboreal
not arboreal
Foraging Ecology
Island Endemic?
no
yes
E
P = 0.901
Morphology PC1
2
0
−2
−4
no
yes
Island endemic?
F
P = 0.038
Morphology PC2
2
1
0
−1
−2
no
yes
Island endemic?

### Supplemental Figure 4

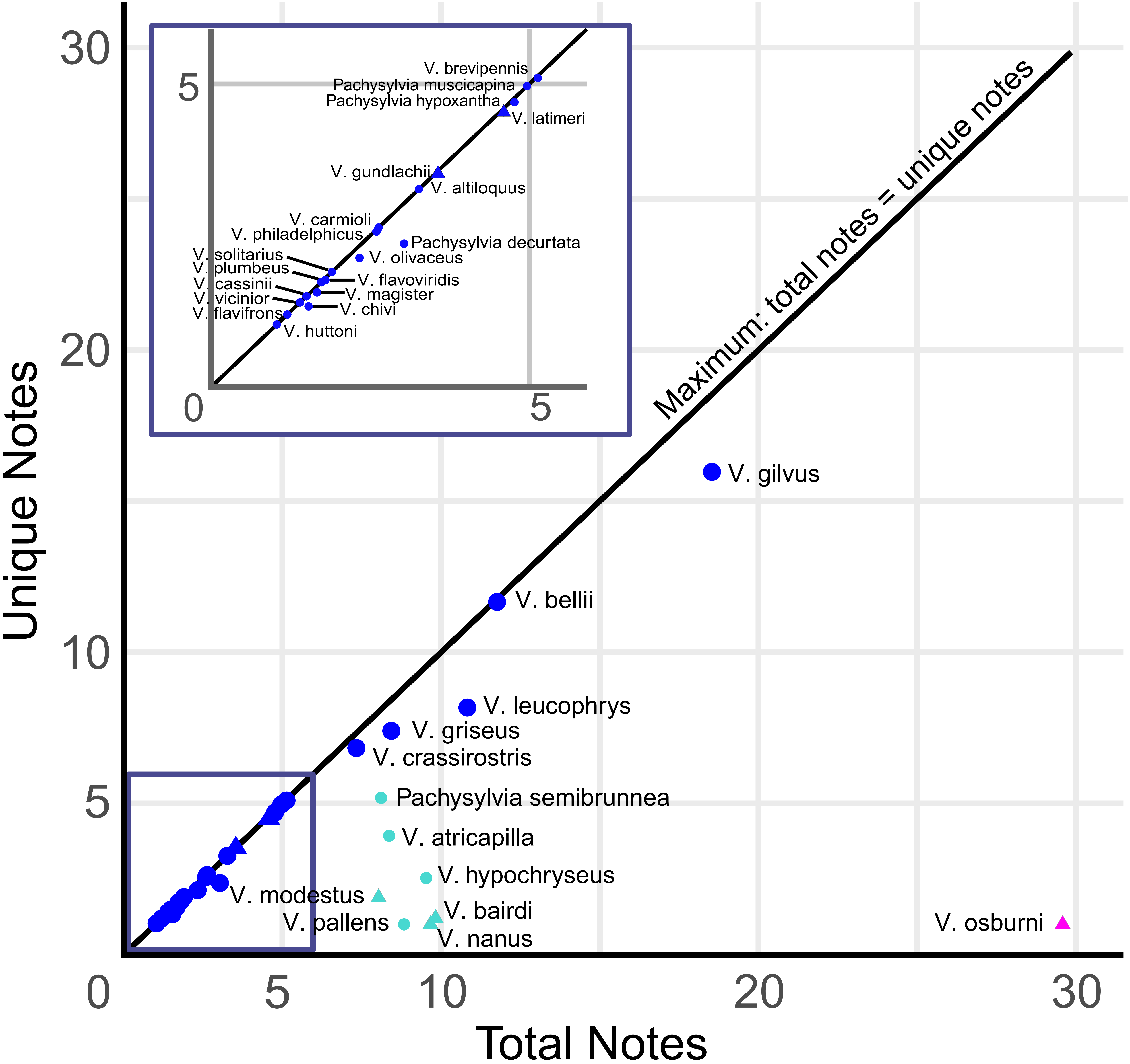

Unique Notes
30
20
10
5
0
5
10
20
30
Total Notes
Maximum: total notes = unique notes
V. gilvus
V. bellii
V. leucophrys
V. griseus
V. crassirostris
Pachysylvia semibrunnea
V. atricapilla
V. hypochryseus
V. modestus
V. bairdi
V. pallens
V. nanus
V. osburni
5
0
5
V. brevipennis
Pachysylvia muscicapina
Pachysylvia hypoxantha
V. latimeri
V. gundlachii
V. altiloquus
V. carmioli
V. philadelphicus
Pachysylvia decurtata
V. solitarius
V. olivaceus
V. plumbeus
V. flavoviridis
V. cassinii
V. magister
V. vicinior
V. chivi
V. flavifrons
V. huttoni

### Supplemental Figure 5

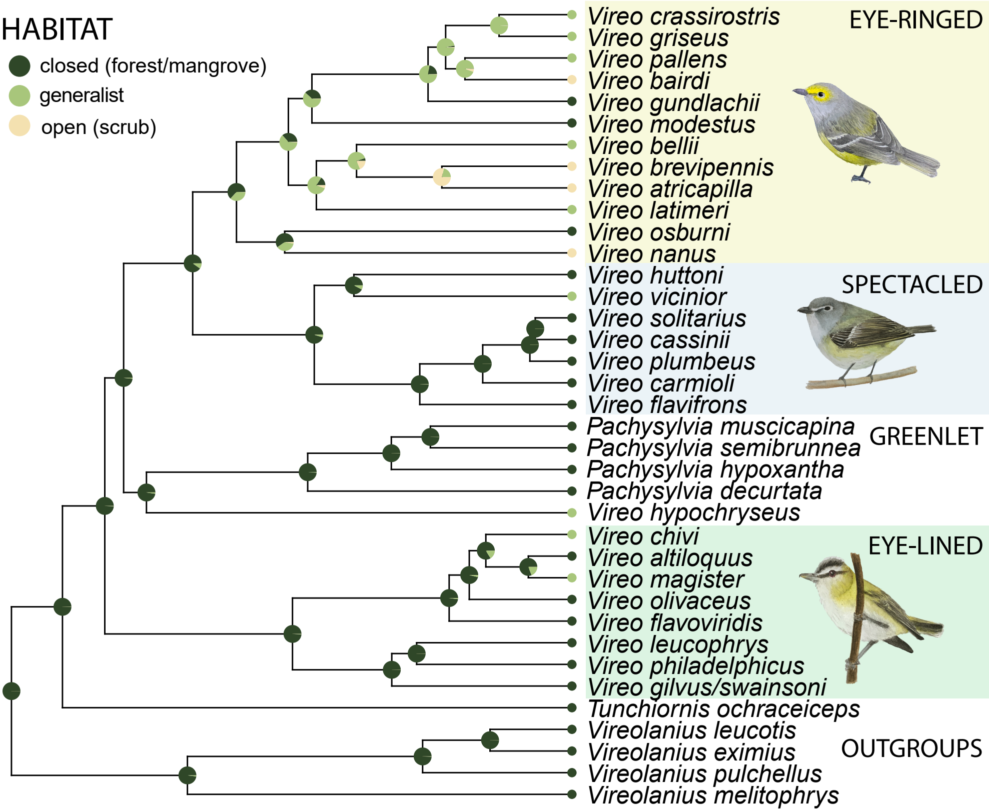

HABITAT
closed (forest/mangrove)
generalist
open (scrub)

EYE-RINGED
Vireo crassirostris
Vireo griseus
Vireo pallens
Vireo bairdi
Vireo gundlachii
Vireo modestus
Vireo bellii
Vireo brevipennis
Vireo atricapilla
Vireo latimeri
Vireo osburni
Vireo nanus

SPECTACLED
Vireo huttoni
Vireo vicinior
Vireo solitarius
Vireo cassinii
Vireo plumbeus
Vireo carmioli
Vireo flavifrons

GREENLET
Pachysylvia muscicapina
Pachysylvia semibrunnea
Pachysylvia hypoxantha
Pachysylvia decurtata
Vireo hypochryseus

EYE-LINED
Vireo chivi
Vireo altiloquus
Vireo magister
Vireo olivaceus
Vireo flavoviridis
Vireo leucophrys
Vireo philadelphicus
Vireo gilvus/swainsoni

Tunchiornis ochraceiceps

OUTGROUPS
Vireolanius leucotis
Vireolanius eximius
Vireolanius pulchellus
Vireolanius melitophrys

### Supplemental Figure 6

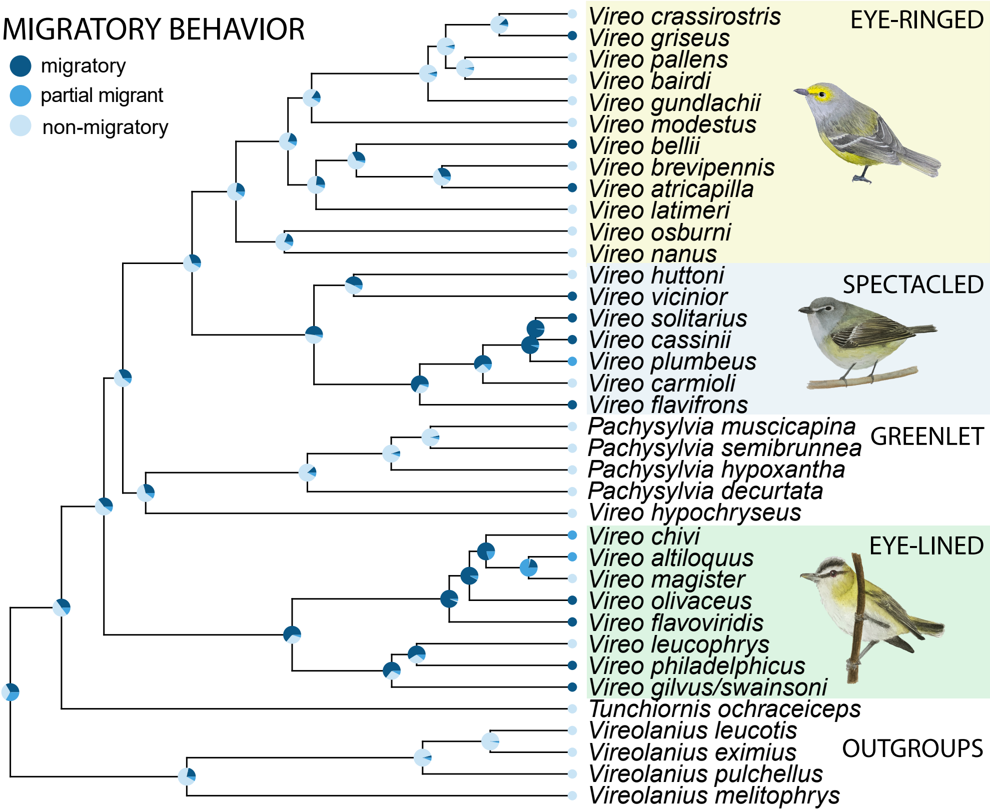

MIGRATORY BEHAVIOR
migratory
partial migrant
non-migratory
EYE-RINGED
Vireo crassirostris
Vireo griseus
Vireo pallens
Vireo bairdi
Vireo gundlachii
Vireo modestus
Vireo bellii
Vireo brevipennis
Vireo atricapilla
Vireo latimeri
Vireo osburni
Vireo nanus
SPECTACLED
Vireo huttoni
Vireo vicinior
Vireo solitarius
Vireo cassinii
Vireo plumbeus
Vireo carmioli
Vireo flavifrons
GREENLET
Pachysylvia muscicapina
Pachysylvia semibrunnea
Pachysylvia hypoxantha
Pachysylvia decurtata
Vireo hypochryseus
EYE-LINED
Vireo chivi
Vireo altiloquus
Vireo magister
Vireo olivaceus
Vireo flavoviridis
Vireo leucophrys
Vireo philadelphicus
Vireo gilvus/swainsoni
Tunchiornis ochraceiceps
OUTGROUPS
Vireolanius leucotis
Vireolanius eximius
Vireolanius pulchellus
Vireolanius melitophrys
